# Targeting CBX2 induces DNA damage, mitotic stress and cell death in glioblastoma

**DOI:** 10.64898/2026.11.30.768551

**Authors:** Danielle Marsh, Grace Lines, Mohd Abdul, Sumeet Sasane, Shailendra Achawal, Chittoor Rajaraman, Adam Razak, Ian S. Scott, John Greenman, Mark A. Wade

## Abstract

**Background:** Glioblastoma (GBM) is the most aggressive primary brain tumour in adults and lacks effective targeted therapies. The functional role of Chromobox 2 (CBX2), a putative oncogenic chromatin regulator, remains poorly defined in GBM. The aim of this study was to characterise the phenotypic and molecular consequences of targeting CBX2 in clinically relevant GBM models to evaluate its potential as a therapeutic target.

**Methods:** The effect of CBX2 inhibition was assessed in patient-derived GBM cells and *ex vivo*-maintained human GBM tissue using the CBX2-specific chromodomain inhibitor SW2_152F. Functional cross-validation was performed using siRNA-mediated *CBX2* silencing in human GBM tissue *ex vivo*. Transcriptomic profiling was integrated with phenotypic analyses of cell proliferation, DNA damage, mitotic progression, and cell death in GBM cells. The effect of CBX2 abrogation in *ex vivo*-maintained tissue was studied using immunohistochemical analyses.

**Results:** CBX2 inhibition dysregulated transcriptional networks governing G_2_/M checkpoint control, DNA damage repair, and mitotic regulation, including downregulation of Forkhead box M1 (FOXM1)-regulated programmes. Concomitantly, GBM cells exhibited increased DNA damage, aberrant mitotic entry and cell death following CBX2 inhibition. Both pharmacological CBX2 inhibition and siRNA-mediated CBX2 depletion preferentially increased DNA damage and apoptosis in GBM tissue samples which exhibited high basal CBX2 expression, supporting a potential relationship between CBX2 expression and dependence on CBX2 for the maintenance of genome integrity and cell survival.

**Conclusions:** This study provides the first functional interrogation of CBX2 in human GBM tissue and identifies this molecule as a critical regulator of mitotic fidelity and tumour cell survival. These findings position CBX2 as a promising therapeutic target in GBM and indicate potential synergy with standard-of-care therapies.

**Key Points:** Targeting CBX2 suppresses FOXM1-driven pro-proliferative transcriptional networks.

CBX2 regulates mitotic fidelity and cell survival in GBM.

Phenotypic effects of CBX2 perturbation are conserved across experimental models.

**Importance of the Study:** GBM remains an incurable tumour, with minimal improvements in patient survival over the past two decades. Prior studies have linked CBX2 overexpression with aggressive phenotypes and poor prognosis in multiple malignancies, yet its functional role in GBM remains largely unexplored. This study provides the first functional interrogation of CBX2 in patient-derived GBM models and validates the relevance of targeting CBX2 in human GBM tissue *ex vivo*. Consistent with previous work, this study supports a role for CBX2 in the maintenance of cell cycle control, mitotic fidelity, and oncogenic signalling networks in GBM, highlighting a conserved molecular vulnerability that can be therapeutically exploited by CBX2 perturbation. Importantly, by integrating pharmacological and RNA-interference approaches, in complementary and physiologically relevant model systems, this study establishes a platform for future target validation studies.

## Introduction

Despite advances in surgical techniques and the widespread adoption of multimodal therapy, GBM remains a devastating disease, with a median survival of approximately 15 months, and a 5-year survival rate less than 5%^1,^. GBM is the most aggressive glioma subtype (grade 4), characterised by an isocitrate dehydrogenase (IDH) wild-type status, and further distinguished by key molecular alterations, including epidermal growth factor receptor (EGFR) amplification, telomerase reverse transcriptase (TERT) promoter mutations, and distinct chromosomal abnormalities^2^. The presence of any of these specific molecular alterations in an IDH wild-type tumour is sufficient for a GBM diagnosis, regardless of histological features^2^. Beyond its genomic landscape, GBM is marked by an infiltrative growth pattern that precludes complete surgical resection; alongside profound cellular and molecular heterogeneity, this contributes to therapeutic resistance and inevitable disease recurrence^3^. Together, these characteristics have limited meaningful improvements in patient outcomes, highlighting the urgent need to identify novel therapeutic targets and to deepen our understanding of the molecular networks that sustain GBM.

Epigenetic dysregulation is a hallmark of many cancers, including GBM, and plays a critical role in the maintenance of malignant phenotypes^4,5^. Polycomb group (PcG) proteins are key epigenetic regulators that control gene expression through chromatin remodelling. CBX2, a chromatin-binding component of canonical Polycomb Repressive Complex 1 (PRC1), classically recognises histone H3 tri-methylation at lysine 27 (H3K27me3) and facilitates chromatin compaction and transcriptional repression^6^. Elevated CBX2 expression has been reported across multiple cancer types, where it is associated with aggressive phenotypes and poor clinical outcomes^7–11^.

Emerging evidence suggests that CBX2 may also contribute to GBM pathobiology. Gene expression analysis has identified increased CBX2 expression in GBM relative to normal brain tissue^12,13^, and studies using established glioma cell lines have implicated CBX2 in the regulation of proliferation, invasion, and therapeutic resistance^14,15^. However, despite these observations, the functional role of CBX2 in clinically relevant GBM models remains poorly defined, and the molecular pathways through which CBX2 supports tumour growth and survival are not fully understood.

Here, we identify CBX2 as a regulator of mitotic fidelity, DNA damage response and cell survival in GBM. Pharmacological inhibition of CBX2-chromatin binding in patient-derived GBM cells with SW2_152F, a selective small-molecule inhibitor of the CBX2 chromodomain (ChD)^13,16,17^, decreased expression of the oncogenic transcription factor FOXM1 with concomitant dysregulation of FOXM1-driven transcriptional programmes that govern DNA repair, G_2_/M checkpoint control and mitotic progression. The resultant transcriptional re-programming led to G_2_/M checkpoint bypass, driving aberrant mitotic entry with unresolved DNA damage and subsequent cell death. These phenotypic effects were conserved between *in vitro* and *ex vivo* GBM models, demonstrating for the first time the utility of pharmacological inhibition of CBX2 in GBM and supporting the translational relevance of CBX2 as a therapeutic target. Furthermore, we demonstrate for the first time the use of gene silencing technology in GBM patient tissue to validate the phenotypes observed following CBX2 inhibition, reinforcing that these effects are CBX2-specific and not artefacts of pharmacological off-target activity.

Collectively, these findings establish CBX2 as regulator of FOXM1-regulated signalling in GBM and suggest that targeting CBX2 chromatin interaction is a novel therapeutic strategy worthy of further study.

## Materials and Methods

### Cell Culture

Patient-derived GBM cell lines, GBM63 and GBM58 (Leeds Neuropathology Research Tissue Bank), were cultured as adherent monolayers on flasks coated with 5 µg/mL poly-L-ornithine (Scientific Laboratory Supplies) and 2 µg/mL laminin (Gibco)^18,19^. GBM63 and GBM58 cells were derived from grade 4 IDH-wildtype (GBM) tumour tissue, which was collected with informed consent from patients undergoing debulking surgery in Leeds Teaching Hospitals Trust by the Leeds Neuropathology Research Tissue Bank (REC reference: 20/YH/0109)^20^. GBM63 cells were derived from an MGMT methylated tumour in the left parietal lobe of a 57-year-old male. GBM58 cells were derived from an MGMT unmethylated tumour in the left temporal lobe of a 66-year-old female. Patient-derived GBM cells were cultured in neurobasal media (Gibco), supplemented with 40 ng/mL recombinant human basic fibroblast growth factor (bFGF; Gibco), 40 ng/mL recombinant human epidermal growth factor (EGF; Gibco), 1% (v/v) serum-free B-27 supplement (Gibco), and 0.5% (v/v) N-2 supplement (Gibco)^20^. Cells were maintained at 37°C in a 5% CO_2_ humidified incubator and passaged when 80% confluent, for a maximum of 10 passages. Cells were passaged by washing with sterile PBS before detachment using TrypLE™ Express Enzyme (3 mL/75 cm^2^, Gibco). Cells were collected in neurobasal media, centrifuged at 300 *x g* for 3 minutes, resuspended, and seeded onto coated plasticware, or ultra-low adhesion plates (Corning) to facilitate spheroid formation. Cells were handled in a class II biological safety cabinet and regularly screened for mycoplasma infection.

### Ex Vivo GBM Tissue Model

Ethical approval was obtained from the Yorkshire & The Humber South Yorkshire Research Ethics Committee (REC reference: 23/YH/0260). Surplus GBM tissue, which was not required for diagnostic pathology, was obtained from patients undergoing debulking surgery at Hull Royal Infirmary (Hull University Teaching Hospitals NHS Trust). At the time of resection, formal tumour grading was not available; all samples were processed accordingly, and molecular classification was incorporated once available.

Immediately following resection, the tissue was placed in DMEM with 4.5 g/L Glucose (Gibco), supplemented with 10% (v/v) foetal bovine serum (FBS; Gibco), and 100 units/mL penicillin and 100 µg/mL streptomycin (Sigma Aldrich), and transported to the University of Hull by a member of the research team, typically arriving within 1 hour of surgical excision.

Tissue samples were maintained in polymethyl methacrylate (PMMA) devices as previously described^21^. Upon receipt in the laboratory, tissue samples were micro-dissected into 20 mg (± 10%) biopsies; avoiding areas of cauterised tissue, necrotic regions and visible vasculature. The micro-biopsies were placed into sterile PMMA devices (Supplementary Figure 1) and connected to 5 mL syringes containing DMEM (+ DMSO/SW2_152F) or Accell™ siRNA Delivery Medium (+ siSCR/siCBX2). Sample dissection, weighing, and device assembly was performed under sterile conditions in a class II biological safety cabinet.

The devices were loaded onto a Harvard Apparatus PHD-ULTRA syringe pump, programmed to deliver treatment medium at a flow rate of 2 µL min^-1^, and maintained at 37°C (Supplementary Figure 2). Effluent was collected into 7 mL containers; after 24 hours of perfusion, effluent containing DMSO/SW2_152F or Accell™ siRNA was aspirated back into depleted syringes. The replenished devices were then reconnected to the apparatus. This cycle was repeated every 24 hours for a total treatment duration of 72 hours.

### CBX2 Inhibitor Treatment and Accell™ siRNA Transfection

For CBX2 inhibitor experiments, patient-derived GBM cells and *ex vivo*-maintained GBM tissue was treated with DMSO or SW2_152F (ranging from 10-100 µM), ensuring that the final percentage of DMSO in culture media was consistent across all arms of the experiment.

For CBX2 knockdown (k/d) experiments, *ex vivo*-maintained tissue was transfected with a custom-designed CBX2-targeting Accell™ siRNA (Horizon Discovery), corresponding to a previously validated CBX2-targeting siRNA sequence^13^ (siCBX2). Control samples were transfected in parallel with non-targeting Accell™ siRNA (siSCR); siRNA sequences are detailed in Supplementary Table 1. Accell™ siRNA stocks (100 µM) were prepared according to the manufacturer’s instructions. GBM tissue was transfected by microfluidic perfusion of 1 µM Accell™ siRNA in Accell™ Delivery Media (Horizon Discovery).

### Protein and Gene Expression Analysis

To assess protein expression, cells were harvested in radioimmunoprecipitation assay (RIPA) buffer and assessed by western blotting as previously described^22^ (antibodies detailed in Supplementary Table 2). Membranes were visualised using a LICORbio® Odyssey® M Imaging System. Densitometry analysis was performed using ImageJ software^23^ and protein expression was normalised to α-tubulin.

For gene expression analysis, RNA was extracted from cells using the PureLink™ RNA Mini Kit (Invitrogen™), and cDNA was generated for analysis by quantitative-PCR (qPCR) as previously described^13^; primer sequences are detailed in Supplementary Table 3. Gene expression was calculated using the ΔΔ−Ct method using RPL13A gene expression as the normalisation control.

### Cell Growth and Spheroid Viability Analysis

Patient-derived GBM cells were treated with SW2_152F (10 - 75µM) for 72 hours and cell growth was assessed by cell counts using a haemocytometer. Proliferation was assessed by measuring 5-bromo-2’-deoxyuridine (BrdU) incorporation using the Cell Proliferation ELISA, BrdU (colorimetric) kit (Roche), according to the manufacturer’s instructions. For spheroid viability analyses, GBM63 and GBM58 cells were seeded at 2,500 cells/well in ultra-low attachment plates. Spheroids were treated with SW2_152F (75 - 100µM) 72 hours post-seeding, and viability was assessed by fluorescent microscopy with fluorescein diacetate (FDA) and propidium iodide (PI) live/dead cell staining, and CellTiter-Glo® 3D (Promega) cell viability assays after 72 hours of treatment. Luminescence was detected using a FLUOstar® Omega microplate reader (BMG Labtech).

### Flow Cytometry

Flow cytometric analyses were performed using an LSRFortessa™ Cell Analyzer (Becton Dickinson) with FACSDiva™ software and analysed using FlowJo™ v10 software. Cell cycle analysis was performed using flow cytometry with propidium iodide (PI) staining as described previously^24^.

Flow cytometric detection of apoptosis was performed using a FITC Annexin V Apoptosis Detection kit with PI (BioLegend), following the manufacturer’s instructions.

### Immunofluorescence

Immunostaining for phosphorylated histone variant H2AX (γH2AX) and phosphorylated histone H3 (pHH3) was performed on patient-derived GBM cells to assess the effects of CBX2 inhibition on DNA damage and mitosis, respectively. Patient-derived GBM cells were seeded in BioCoat™ Poly-D-Lysine/Laminin Culture Slides (Corning) and incubated for 24 hours at 37°C, 5% CO_2_ before treatment with SW2_152F for 72 hours. Cells were fixed with 4% (w/v) paraformaldehyde and permeabilised with 0.2% (v/v) Triton X-100. Cells were blocked with 3% (w/v) BSA, 0.1% (v/v) Triton X-100 before adding diluted primary antibodies (Supplementary Table 4). Cells were incubated with primary antibodies overnight at 4°C before washing with PBS and incubating with fluorescent-conjugated secondary antibodies for 1 hour at 37°C (dry) in the dark. Glass coverslips (22mm x 50mm) were mounted using VECTASHIELD Vibrance[R] Antifade Mounting Medium with DAPI (Vector Laboratories), and stained samples were imaged using a Carl Zeiss™ Axio Vert.A1 FL-LED Inverted Microscope.

Terminal deoxynucleotidyl transferase dUTP nick end labeling (TUNEL) assays were performed on patient-derived GBM cells following treatment with 75 µM SW2_152F for 72 hours using the *in-situ* cell death detection kit, Fluorescein (Roche), following the manufacturer’s instructions.

### Immunohistochemistry (IHC)

Micro-dissected GBM tissue was fixed overnight with 4% (w/v) paraformaldehyde in PBS (pH 7.4). Formalin-fixed tissue specimens were processed, paraffin embedded, sectioned, and subjected to immunohistochemical analysis. Following deparaffinisation, rehydration, citrate-based antigen retrieval (pH 6.0), and blocking, sections were incubated overnight at 4°C with primary antibodies (Supplementary Table 5). Immunoreactivity was detected using SignalStain Boost® Detection Reagent (HRP, Rabbit; Cell Signalling Technology) and visualised with 3,3′-diaminobenzidine (DAB; Cell Signalling Technology). Sections were counterstained with Harris Haematoxylin (Sigma Aldrich), dehydrated, and coverslips mounted with DPX (Sigma Aldrich).

### CellProfiler® Analysis

Stained samples were imaged using an Olympus IX71 microscope (40× magnification) with CellSens software (version 1.18), 15-30 images were acquired per sample (Supplementary Table 6). Images were imported into CellProfiler® (version 4)^25^, using a previously described pipeline^21^. The positive cell index was calculated as:

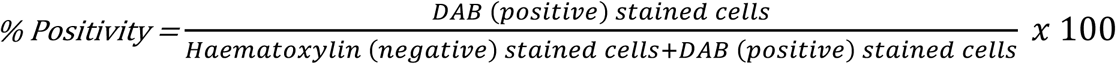

CellProfiler® was also utilised to calculate H-score, which incorporates both the proportion of positive cells and the staining intensity. Positive cells were classified into low, medium, or high staining intensity categories based on predefined intensity thresholds, and H-scores were calculated from the percentage of cells within each category (Supplementary Figure 3).

### RNA-sequencing and Gene Set Enrichment Analysis

GBM63 cells were treated with 0.05% (v/v) DMSO or 75 µM SW2_152F for 72 hours prior to RNA extraction. RNA samples were submitted to Novogene® (Cambridge, UK) for library preparation and sequencing using the Illumina NovaSeq 6000 platform. Sequencing reads were aligned to the human reference genome using HISAT2, and gene expression was quantified by Novogene® using Fragments Per Kilobase of transcript per Million mapped reads (FPKM)^26^. Differential gene expression analysis was performed using DESeq2^27^, with calculated p-values adjusted using the Benjamini-Hochberg false discovery rate (FDR) correction (padj).

CBX2 regulated genes were analysed using gene set enrichment analysis (GSEA) software^28^. GSEA was performed on genes significantly (padj<0.05) up or down regulated 1.5-fold (log2 fold change = ±0.585) following CBX2 inhibition. Enrichment was tested against the “HALLMARK” curated gene set from the Human Molecular Signatures Database (MSigDB)^28^. Co-ordinated transcriptional changes across biological pathways were quantified using the normalised enrichment score (NES). RNA sequencing data has been deposited in NCBI’s Gene Expression Omnibus and is accessible through the GEO Series accession number (GSE345625).

### Correlation Analysis of Patient Data Sets

GBM datasets from the The Cancer Genome Atlas (TCGA) PanCancer Atlas were analysed using the cBioPortal for Cancer Genomics^29^. Pairwise correlations between CBX2 and all other genes were calculated using Spearman’s rank correlation coefficient (ρ) to identify genes positively correlated with CBX2 expression in GBM tissue.

### Statistical Methods

Statistical analyses were performed using GraphPad Prism (version 11.0). Unless otherwise stated, data are presented as mean ± SEM from three independent experiments. Data normality was assessed using the Shapiro–Wilk test and Q-Q plot inspection where appropriate. Statistical significance was defined as P<0.05. Specific statistical methods are detailed in figure legends.

## Results

### CBX2-chromatin interactions are required for GBM cell viability

Previous studies have demonstrated a potential oncogenic role for CBX2 in GBM; however, to date this has only been investigated in established cell line models using gene-silencing approaches^14,15^. It remains unclear whether the chromatin-binding capacity of CBX2 is functionally required for GBM growth and survival. Here, we investigated whether preventing CBX2-chromatin binding using a CBX2 ChD inhibitor (SW2_152F) suppresses tumour cell growth using patient-derived cell lines (GBM63 and GBM58). SW2_152F binds the CBX2 ChD with high affinity (Kd = 80 nM) and exhibits 24- to 1000-fold selectivity for CBX2 over other Chromobox paralogues *in vitro*^16^. Studies have confirmed selective target engagement in various cell types^13,16,17^, supporting the utility of SW2_152F as a tool to functionally interrogate CBX2-chromatin binding. Patient-derived cell cultures were used in the study as they better retain the molecular and phenotypic characteristics of primary tumours and previous RNA-sequencing analysis demonstrated that CBX2 expression is substantially greater in these patient-derived GBM cells compared to a commonly used established glioma cell line^30^ (Supplementary Figure 5).

Treatment of GBM58 and GBM63 cells with SW2_152F produced a dose-dependent reduction in cell number, with significant decreases observed at 50 μM and 75 μM in both cell lines. Treatment with 75 µM SW2_152F reduced GBM63 and GBM58 cell numbers by 65% (±5%) and 46% (±10%), respectively, relative to the vehicle controls (Figure 1A). The concentrations of inhibitor required to see reduction in cell number is comparable to concentrations reported in other studies using SW2_152F to prevent CBX2 chromatin binding and to observe phenotypic effects^13,16,17^. The inhibitor concentrations required reflect the cellular permeability characteristics of SW2_152F, with a reported CP₅₀ of 6.2 ± 1.0 µM for its chloroalkane-conjugated derivative^16^; necessitating higher extracellular concentrations to achieve sufficient intracellular target engagement.

**Figure 1.**
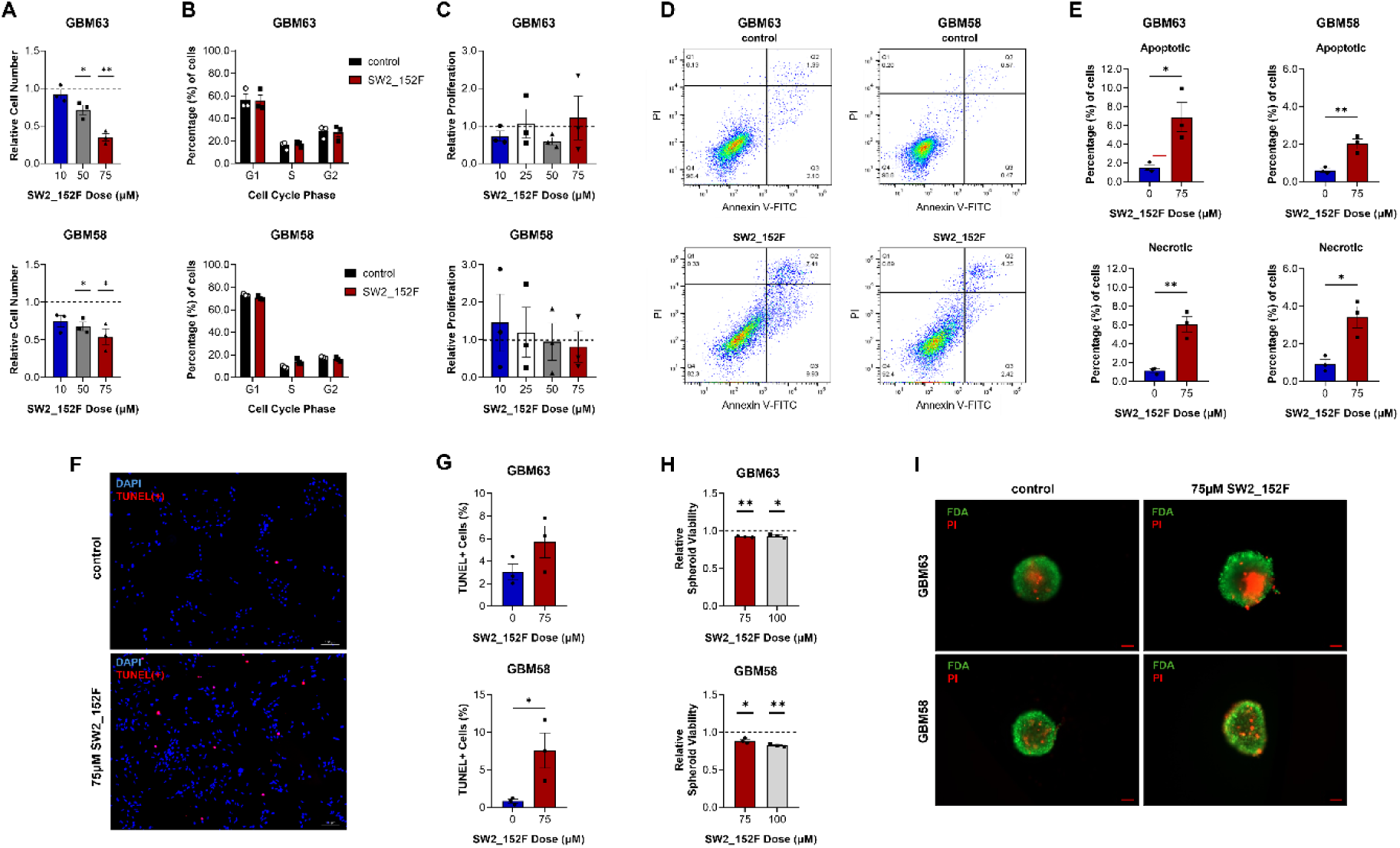
CBX2-chromatin interactions are required for patient-derived GBM cell viability. GBM63 and GBM58 cells and spheroids were treated with SW2_152F for 72 hours prior to cell growth and cell death analyses. Data are presented as the mean from three independent experiments ± SEM, *P<0.05, **P<0.01. (A) Cell growth analysis. Cell number is shown relative to control cells treated with 0.05% (v/v) DMSO. Statistical significance was determined by one-sample t-test (hypothetical mean = 1.0). (B) Cell cycle analysis by flow cytometry with propidium iodide staining in GBM cells following treatment with 75µM SW2_152F for 72 hours. Data are presented as the mean from three independent experiments ± SEM. Statistical significance was determined by multiple t-tests using the Holm-Sidak method. (C) Assessment of the effects of SW2_152F treatment on cell proliferation by measurement of BrdU incorporation. Proliferation is shown relative to the vehicle control. Statistical significance was assessed by one-sample t-test (hypothetical man = 1.0). (D) Gating strategy for apoptosis/necrosis detection by flow cytometry with Annexin V and PI staining. Q2 = necrotic/late apoptotic cells, Q3 = apoptotic cells. (E) Analysis of the proportion of apoptotic and necrotic/late apoptotic cells following treatment with 75µM SW2_152F by Annexin V/PI flow cytometry; statistical significance was determined by unpaired t-test. (F) Cell death analysis by TUNEL assay. Representative images (10x magnification) of GBM58 cells are shown, cells were counterstained with DAPI to visualise nuclei (blue); TUNEL (red), scale bar = 100 µm. (G) The percentage (%) of TUNEL positive (+) cells was determined by manual counting. Statistical significance was determined by unpaired t-test. (H) Assessment of spheroid viability by CellTiter-Glo® 3D cell viability assay. Viability is shown relative to vehicle control spheroids. Statistical significance was determined by one-sample t-test (hypothetical mean = 1.0). (I) Imaging of live/dead cells in GBM spheroids by fluorescent microscopy with fluorescein diacetate (FDA) and propidium iodide (PI) staining. Representative images (10x magnification) of three independent experiments, scale bar = 100 µm.

To determine whether reduced cell number resulted from cell death or via cytostatic mechanisms, Annexin V/PI flow cytometry and BrdU proliferation assays were performed following treatment with 75 μM SW2_152F for 72 hours. CBX2 inhibition did not cause significant redistribution of cells across the G_1_, S, or G_2_/M phases of the cell cycle, and there was no difference in BrdU incorporation between untreated and SW2_152F-treated GBM58 and GBM63 cells, indicating no difference in proliferative capacity of the cell population and no induction of checkpoint stalling (Figure 1B-C). However, treatment did significantly increase both early apoptotic and late apoptotic/necrotic cell populations in both cell lines (Figure 1D-E). TUNEL assays further supported the induction of apoptotic DNA fragmentation following CBX2 inhibition (Figure 1F-G). Moreover, CBX2 inhibition in 3D GBM63 and GBM58 spheroids caused a decrease in cell viability (Figure 1H), and spheroids treated with SW2_152F appeared less structurally stable than vehicle control-treated spheroids (Figure 1I).

Together, these findings demonstrate that CBX2-chromatin interactions are required for the survival of patient-derived GBM cells, with disruption of CBX2 chromatin binding reducing cell number predominantly through induction of cell death rather than cell-cycle arrest or suppression of proliferative capacity.

### Targeting CBX2 disrupts a FOXM1–PLK1-associated transcriptional programme required for genome maintenance and mitotic fidelity

Correlative analyses have implicated CBX2 with oncogenic signalling pathways in GBM^13,14^, however, its regulatory role within these pathways remains poorly defined through direct transcriptomic investigations. To define the transcriptional consequences of CBX2 inhibition in GBM and to elucidate potential mechanisms by which CBX2 inhibition induces GBM cell death RNA-sequencing analysis was performed on GBM63 cells following treatment with 75 μM SW2_152F for 72 hours. Differential gene expression analysis identified 1,914 significantly (padj<0.05) upregulated and 2,090 downregulated transcripts following CBX2 inhibition (Supplementary Figure 5). Interestingly, GSEA identified that following CBX2-inhibition genes associated with G_2_/M checkpoint signalling were downregulated (Figure 2A), despite cell cycle analysis demonstrating no G2/M cell cycle arrest and unchanged proliferative capacity of cells following CBX2 inhibition (Figure 1B-C). To confirm the lack of G_2_/M arrest following CBX2 inhibition the phosphorylation status of CDK1, an important marker of G_2_/M checkpoint activation, was assessed by western blot. CBX2 inhibition did not induce phosphorylation of CDK1, thereby confirming lack of G_2_/M checkpoint response (Figure 2B), this was despite an upregulation in *WEE1* expression (Supplementary Figure 6), a key CDK1 kinase, indicating a decoupling of transcriptional responses and functional CDK1 control.

**Figure 2.**
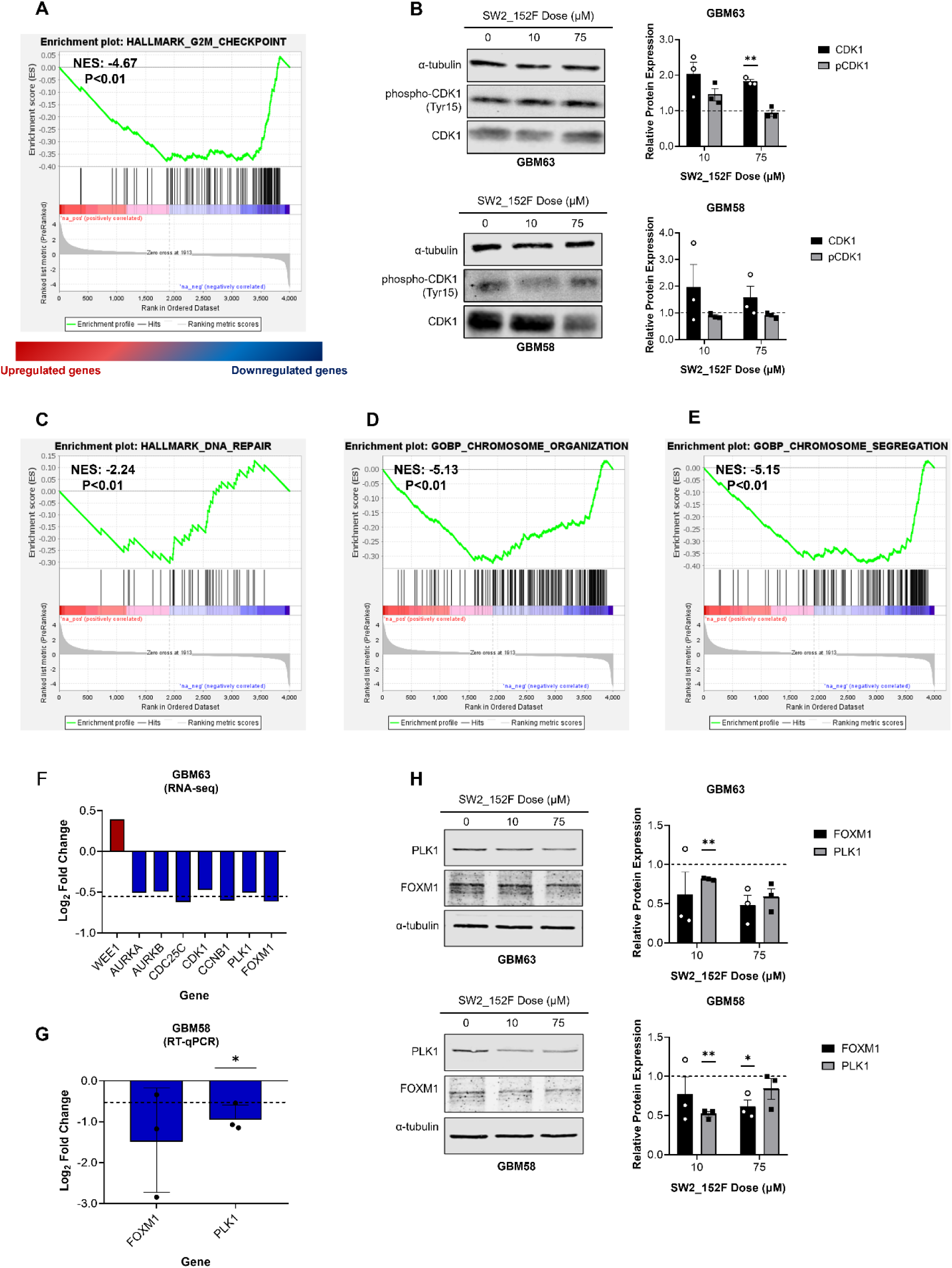
CBX2 regulates FOXM1-associated transcriptional networks involved in G_2_/M checkpoint signalling, DNA repair, and mitosis. (A) Negative enrichment of genes associated with “HALLMARK G2/M CHECKPOINT” in GBM63 cells following treatment with 75 μM SW2_152F for 72 hours. GSEA of the CBX2-regulated transcriptome (genes significantly (padj<0.05) upregulated (n=1,914) and downregulated (2,090) 1.5-fold following CBX2 inhibition, compared to the DMSO control) against the “Hallmark” curated dataset. NES: Normalised enrichment score, P: nominal p-value. (B) Western blot analysis of total CDK1 levels and CDK1 phosphorylation at Tyrosine-15 (Tyr15) in GBM cells following treatment with 10µM or 75µM SW2_152F for 72 hours. Left panel shows representative western blot images. Right panel shows total CDK1 and phospho-CDK1 levels; CDK1/phospho-CDK1 levels were normalised to α-tubulin and made relative to vehicle control-treated cells. Data are presented as the mean from three independent experiments ± SEM, statistical significance was determined by one sample t-test (hypothetical mean = 1.0). **P<0.001. (C) Significant negative enrichment of genes associated with “HALLMARK DNA REPAIR” in GBM63 cells following treatment with 75 μM SW2_152F for 72 hours. Following treatment with 75 μM SW2_152F for 72 hours, GBM63 cells also exhibited significant negative enrichment of genes associated with “GOBP CHROMOSOME ORGANIZATION” (D) and “GOBP CHROMOSOME SEGREGATION” (E); GSEA on genes significantly (padj<0.05) downregulated (1.5-fold) using the “Gene Ontology Biological Process (GOBP)” curated dataset within MSigDB. (F) RNA-sequencing analysis of G_2_/M checkpoint/DNA repair associated genes in GBM63 cells. (G) Analysis of FOXM1 and PLK1 mRNA expression in GBM58 cells following 75 μM SW2_152F treatment for 72 hours by RT-qPCR (comparative Ct method). Expression was normalised to the expression of RPL13A; gene expression in the SW2_152F-treated cells was made relative to the respective control, then Log2 transformed. Data are presented as mean Log2 fold change ± SEM, n=3. Statistical significance was determined by one-sample t-test (hypothetical mean = 0.0), *P<0.05. (H) Western blot analysis of FOXM1 and PLK1 protein levels in GBM63 and GBM58 cells following treatment with SW2_152F for 72 hours. Protein expression is normalised to α-tubulin and is shown relative to the vehicle control, n=3, statistical significance was determined by one-sample t-test (hypothetical mean = 1.0) *P<0.05, **P<0.01.

GSEA analysis also identified downregulation of genes associated with DNA repair, chromosome organisation and chromosome segregation (Fig 2C-E). Pathway-focused interrogation revealed that among the most significantly downregulated genes in response to CBX2 inhibition were the transcription factor FOXM1, and its target genes; polo-like kinase 1 (PLK1), cyclin B1 (CCNB1), cell division cycle 25C (CDC25C), and aurora kinases A and B (AURKA/AURKB) (Fig 2F). The FOXM1-PLK1 regulatory axis is essential for successful chromosome segregation, genome stability, DNA damage response at the G_2_/M checkpoint and, ultimately, successful completion of mitosis. CBX2 inhibition induced downregulation of *FOXM1* and *PLK1* was validated in GBM58 cells by RT-qPCR (Figure 2G) and, consistent with these transcriptional changes, treatment with SW2_152F reduced FOXM1 and PLK1 protein expression in both GBM cell lines (Figure 2H).

Together, these findings indicate that CBX2-chromatin binding supports a FOXM1-PLK1-centred transcriptional programme in GBM cells. Disruption of this axis suppresses key regulators of DNA repair, chromosome organisation and mitotic progression without activating a sustained G_2_/M checkpoint response, thereby providing a potential mechanism through which CBX2 inhibition could promote cell death.

### Preventing CBX2-chromatin binding permits mitotic entry in the presence of DNA damage

Given the transcriptional evidence that FOXM1 regulated DNA damage response and genome stability mechanisms may be suppressed by CBX2 inhibition we next tested whether patient-derived GBM cells accumulate DNA damage following CBX2 inhibition. GBM58 and GBM63 cells were treated with 10 and 75µM of SW2_152F for 72 hours and then immunoassayed for γH2AX, a DNA double-strand break marker. GBM63 cells exhibited a significant increase in γH2AX positivity (defined as cells with >5 γH2AX foci^31^) following treatment with SW2_152F, even with a lower inhibitor concentration (Figure 3A). Although not reaching significance, GBM58 cells similarly exhibited a similar trend toward increased γH2AX positivity following treatment with SW2_152F, relative to vehicle control cell (Figure 3A).

**Figure 3.**
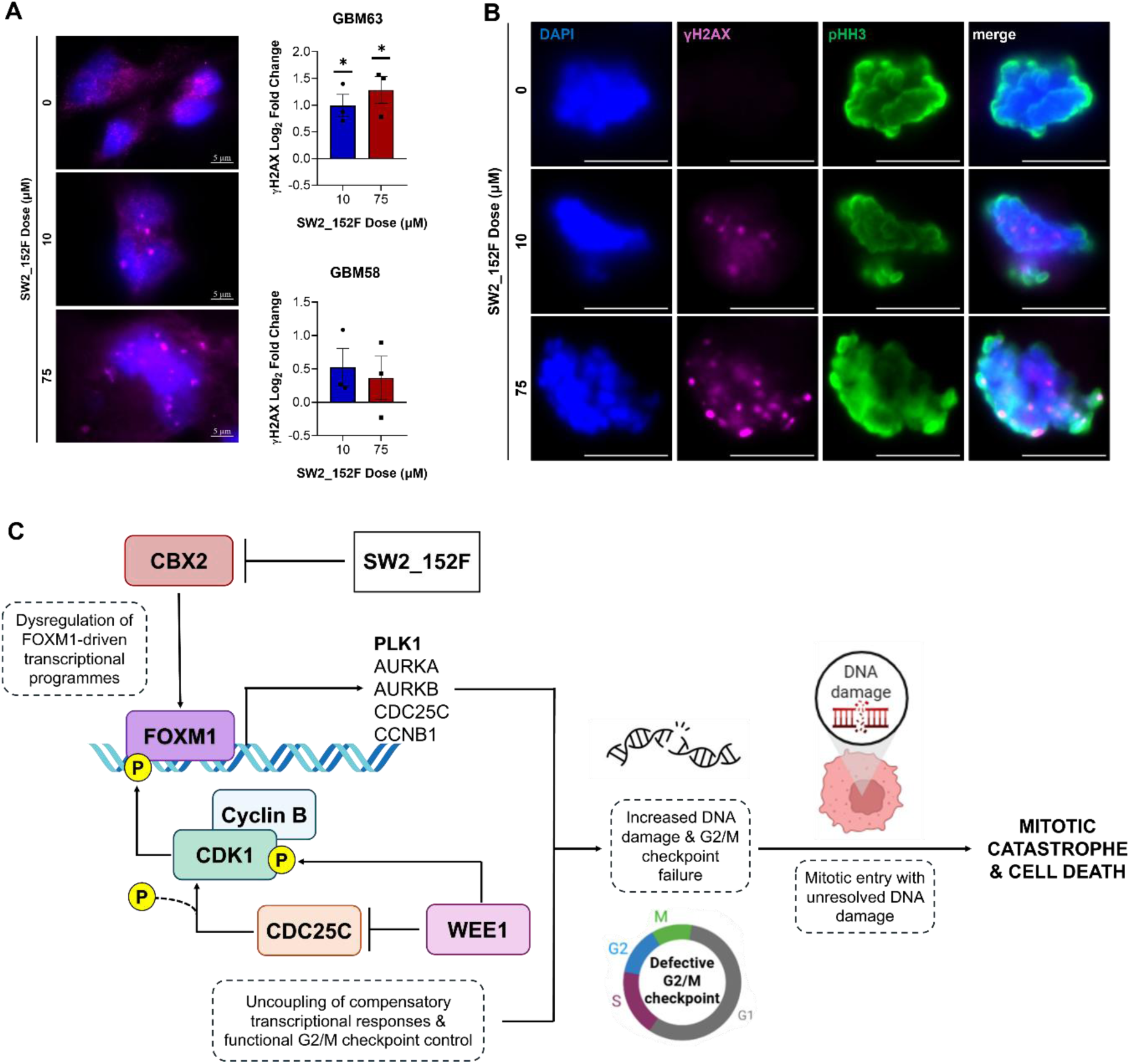
Targeting CBX2 permits mitotic entry in the presence of unresolved DNA damage. (A) Immunostaining for γH2AX to assess DNA damage in GBM63 and GBM58 cells following treatment with SW2_152F for 72 hours. Left panel shows representative images of GBM63 cells treated with 10 μM or 75 μM SW2_152F alongside a 0.05% (v/v) DMSO vehicle control (0); images were taken at 100x magnification with regions of interest expanded using Zeiss Zen software, scale bar = 5 μm. Right panel shows show the relative γH2AX positivity normalised to the DMSO control and Log_2_ transformed; positive cells were defined as >5 γH2AX foci (pink). Data are presented as mean ± SEM, n=3. Statistical significance was determined by one sample t-test (hypothetical mean = 0), *P<0.05. (B) Immunofluorescent images of GBM63 cells co-stained for DNA damage marker phospho-Histone H2AX (γH2AX; AlexaFluor 488, pseudo-coloured pink using Zeiss Zen software) and mitosis marker phospho-Histone H3 (pHH3; AlexaFluor 594, pseudo-coloured green). Cells were counterstained with DAPI to visualise nuclei, scale bar = 10 μm. Images are representative of three independent experiments. (C) Schematic representation of proposed effect of CBX2 inhibition on FOXM1-associated transcriptional networks governing G_2_/M checkpoint control, DNA repair, and mitotic fidelity.

Given that CBX2 inhibition suppresses G_2_/M checkpoint signalling without inducing cell cycle arrest we next investigated whether cells were able to pass this checkpoint and enter mitosis before DNA damage was resolved. GBM63 cells were treated with SW2_152F followed by fixation and co-staining for γH2AX and the mitotic marker pHH3. pHH3-positive (mitotic) cells retained prominent γH2AX foci following CBX2 inhibition but were not present in control cells, indicating that mitotic entry can occur in the presence of unresolved DNA damage following CBX2 inhibition (Figure 3B).

Collectively, these findings indicate that disruption of CBX2-chromatin binding compromises the coordination between genome integrity and mitotic progression. Despite accumulating DNA damage, CBX2-inhibited GBM cells remain capable of entering mitosis, providing an explanation for the absence of G_2_/M arrest observed following treatment. Inappropriate entry into mitosis with unresolved DNA damage is a well-documented pre-requisite to mitotic catastrophe^32^, an oncosuppressive mechanism that occurs in response to severe mitotic stress, driving cells into an irreversible fate of death or senescence preventing the propagation of defective cells^33^. Decoupling of compensatory transcriptional responses and functional CDK1 control was also observed via upregulation of *WEE1* (Supplementary Figure 6) without CDK1 activation (Figure 2B). This is consistent with early descriptions of mitotic catastrophe, in which dysregulated WEE1-CDK1 interactions led to aberrant mitotic progression and subsequent cell death in fission yeast^34^. We propose that CBX2 inhibition allows progression through mitosis with unresolved DNA damage while suppressing chromosome organisation and segregation transcriptional programmes, which creates a state of mitotic vulnerability that ultimately contributes to the observed cell-death phenotype (Figure 3C).

### Targeting CBX2 increases DNA damage and cell death in ex vivo-maintained GBM tissue

Correlative analysis of the TCGA PanCancer Atlas Glioblastoma Multiforme dataset using cBioPortal^29^ showed that *FOXM1* and *PLK1* expression is positively correlated with CBX2 expression in GBM tissue, consistent with the *in vitro* finding that CBX2 promotes FOXM1-regulatory signalling in GBM (Figure 4A-B).

**Figure 4.**
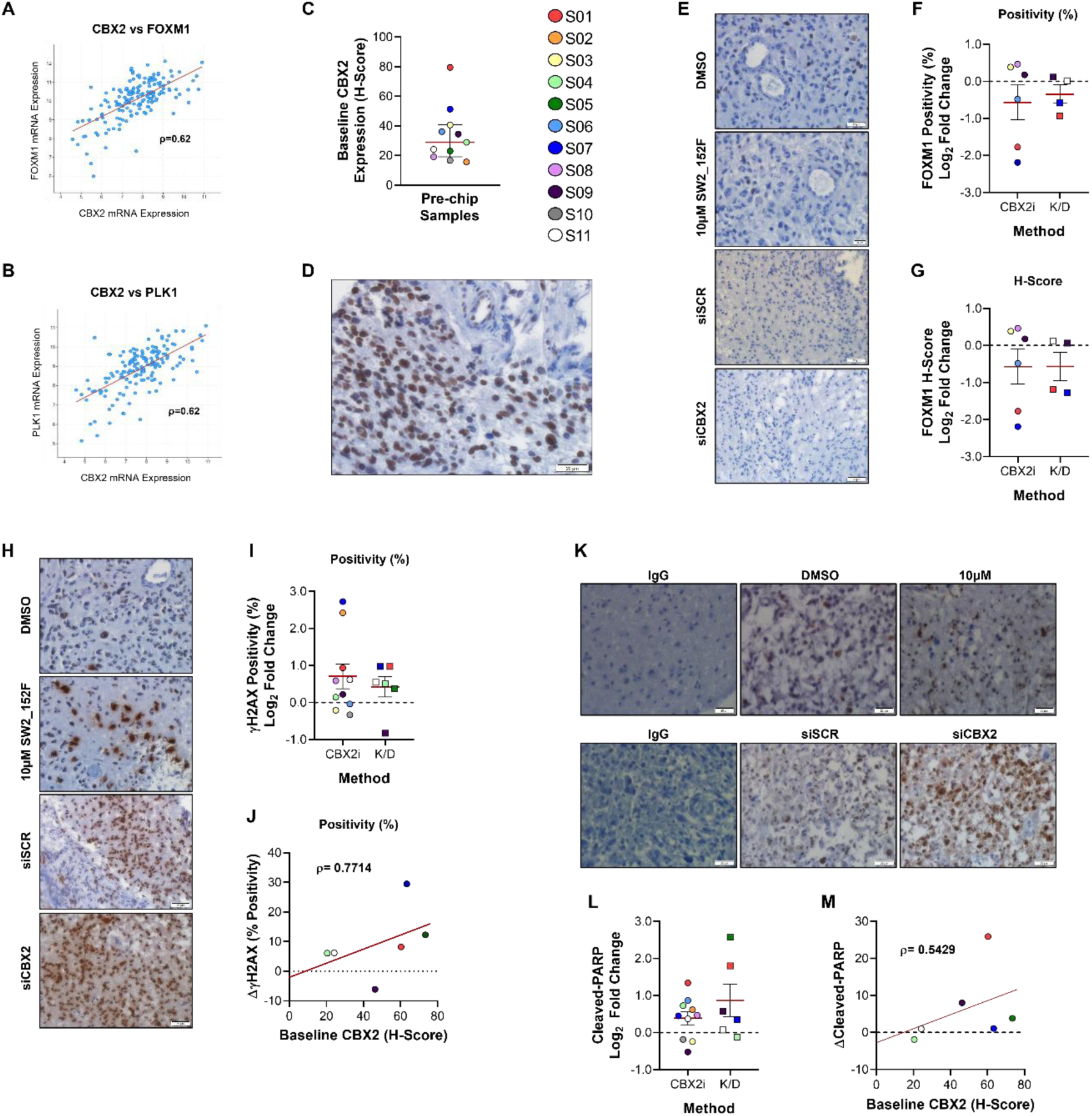
Targeting CBX2 reduces FOXM1 expression and promotes DNA damage and cell death in GBM tissue ex vivo. Correlation of FOXM1 mRNA expression (A) and PLK1 mRNA expression (B) with CBX2 mRNA expression in GBM tissue; cBioPortal analysis of the TCGA PanCancer Atlas Glioblastoma Multiforme dataset, ρ; Spearman co-efficient, P<0.05. (C) Immunohistochemical analysis of CBX2 expression (H-Score) in pre-chip GBM tissue samples (n=11). (D) Representative image (40x magnification) of CBX2 immunohistochemical staining, scale bar = 20 µm. Data are presented as median (red line) with interquartile range. (E) Representative images of immunohistochemical staining of FOXM1 in GBM tissue, images taken at 40x magnification, scale bar = 20 μm. (F) Relative fold change in FOXM1 percentage (%) positivity following CBX2 inhibition with 10 μM SW2_152F (n=6, P=0.280) and knockdown (k/d) (n=4, P=0.261). Samples exhibiting <1% staining positivity were classified as “FOXM1 negative” and were excluded from analysis. Fold change values (relative to the DMSO/siSCR controls) were log2 transformed and statistical significance was determined by one sample t-test (hypothetical mean = 0), data are presented as mean (red line) ± SEM. (G) Relative fold change in FOXM1 H-Score following CBX2 inhibition (n=6, P=0.280) and k/d (n=4, P=0.237). (H) Representative image (40x magnification) of γH2AX immunohistochemical staining, scale bar = 20 µm. (I) Relative fold change in γH2AX % positivity following CBX2 inhibition (n=10, P=0.064) and k/d (n=6, P=0.178). (J) Correlation between baseline CBX2 expression and k/d induced change in γH2AX % positivity (n=6, P=0.103). Correlations were assessed using Spearman’s rank correlation co-efficient (ρ). The solid red lines represent the least-squares linear regression fit and is shown for visualisation of the overall data trend only. (K) Representative staining images (40x magnification) of immunohistochemical analysis of cleaved-PARP in GBM tissue, scale bar = 20 µm. (L) Relative fold change in cleaved-PARP % positivity following CBX2 inhibition (n=10, P=0.058) and k/d (n=6, P=0.102). (M) Correlation between baseline CBX2 expression and k/d induced change in cleaved-PARP % positivity (P=0.297).

We therefore next assessed whether the phenotypic and molecular effects of targeting CBX2 in patient-derived GBM cells were also observed in GBM tissue using a translationally relevant microfluidic *ex vivo* GBM tissue model^21,35^. The functional effects of preventing CBX2-chromatin binding with SW2_152F were cross-validated by siRNA-mediated *CBX2* silencing in *ex vivo*-maintained GBM tissue to provide further evidence that any observed changes were due to a CBX2-specific effect (Supplementary Figure 8). In total, 10 GBM tissue samples were treated with 10µM SW2_152F, and 9 were transfected with Accell™ siRNA; clinical data for each patient donor is shown in Table 1. Immunohistochemical analysis revealed heterogeneous CBX2 expression across GBM tissue samples, with a median H-score of 28.94 (IQR, 19.14–40.60; Figure 4C-D). CBX2 k/d was deemed successful, defined by a reduction in the CBX2 H-Score (Supplementary Figure 2), in 6 of the samples transfected with Accell™ siRNA. Only samples in which successful CBX2 k/d had been confirmed were subject to further immunohistochemical analyses; detailed in Supplementary Table 6.

**Table 1.**
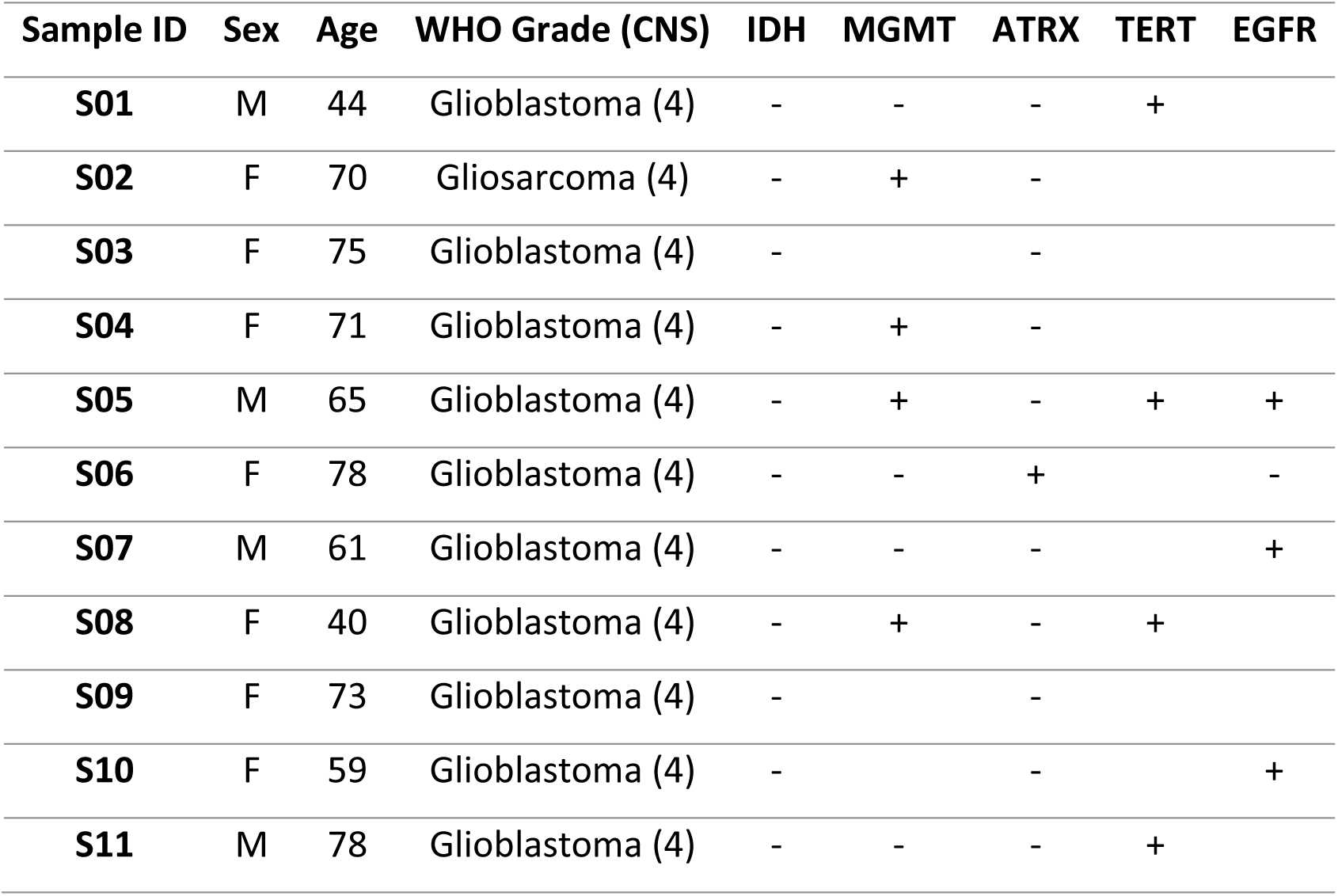
Clinical data for donor samples.

First, we assessed whether CBX2 inhibition and k/d affected FOXM1 expression in GBM tissue. Samples exhibiting <1% staining positivity for FOXM1 at basal levels were classed as “FOXM1 negative” and excluded from this analysis. Consistent with the *in vitro* findings, immunohistochemical assessment in *ex vivo* GBM tissue demonstrated a trend for reduced FOXM1 expression in tissues which express FOXM1 following both pharmacological inhibition and depletion of CBX2, although the effect was heterogenous between samples (Figure 4E-G). Notably, GBM tumours with the highest basal CBX2 expression (S01 and S07) exhibited the greatest reduction in FOXM1 expression upon CBX2 perturbation (Figure 4F-G), which was observed using both experimental approaches. This concordant response suggests that the magnitude of FOXM1 suppression following CBX2 perturbation may be influenced by basal CBX2 expression, raising the possibility that CBX2-high GBM tumours are particularly dependent on CBX2 for maintenance of FOXM1 expression.

Next, we assessed the effect of CBX2 inhibition and depletion on the level of DNA damage. Both CBX2 inhibition and depletion increased DNA damage in GBM tissue, indicated by fold change increases in γH2AX positive cells following CBX2 inhibition (Figure 4H-J). Again, samples S01 and S07, which had the highest basal expression of CBX2, showed more pronounced DNA-damage induction effects following both CBX2 inhibition and k/d. In k/d samples there was also a positive correlation trend (spearman’s rank correlation co-efficient=0.7714) between basal CBX2 expression and increase in γH2AX positivity following CBX2 k/d, supporting a potential relationship between CBX2 expression and dependence on CBX2 for maintenance of genome integrity. Notably, only one of six samples (S09) failed to exhibit an increase in γH2AX positivity following CBX2 k/d and this sample had the poorest CBX2 k/d performance of all samples, with only a 10% reduction in CBX2 H-Score following transfection (Supplementary Figure 8).

Finally, CBX2 inhibition and depletion were also shown to increase the percentage of cells positive for the apoptotic marker cleaved-PARP, indicating increased cell death following CBX2 perturbation, as was also observed in the *in vitro* models (Figure 4K-M). Histological examination of GBM tissue further supported increased tumour cell death following both pharmacological inhibition and depletion of CBX2 (Supplementary Figure 10).

Together, these findings indicate that the molecular and phenotypic effects of targeting CBX2 observed in patient-derived GBM cell models are also evident in *ex vivo*-maintained GBM tissue. Both pharmacological inhibition and genetic depletion of CBX2 were associated with reduced FOXM1 expression, increased DNA damage and increased apoptotic cell death, although these effects were heterogeneous between patient samples and did not reach statistical significance at the cohort level. Notably, some of the strongest responses were observed in tumours with high basal CBX2 expression, raising the possibility that CBX2 expression may influence sensitivity to CBX2 perturbation. Whilst requiring validation in larger patient cohorts, these findings support the relevance of the CBX2-associated genome maintenance and cell-survival phenotype within the GBM tissue environment and provide further rationale for investigating CBX2-chromatin interactions as a potential therapeutic vulnerability in GBM.

## Discussion

Previous studies have implicated CBX2 in the pathogenesis of multiple malignancies, where elevated CBX2 expression is consistently associated with aggressive phenotypes and poor prognoses^7,8,10,11,13,17,36,37^. Genotranscriptomic analyses have similarly reported that CBX2 is elevated in GBM^7,13^, and that this overexpression is associated with recurrence, treatment resistance, and reduced overall survival^14,15^. Despite associative evidence, there remains a paucity of direct functional studies of CBX2 in GBM. Current evidence suggests that CBX2 promotes GBM cell survival, proliferation, invasion and therapeutic resistance, via epigenetic repression of the tumour suppressor PTEN^14^, and downstream activation of the PI3K/Akt/mTOR oncogenic signalling pathway^14,15^. A limitation of these studies are that they were exclusively undertaken in long-established GBM cell lines which, while useful, have limited translational relevance and insufficiently recapitulate the molecular, cellular, and microenvironmental complexity of human tumours. This study employs clinically relevant, patient-derived, and *ex vivo,* GBM tissue models and identifies CBX2 as a regulator of GBM cell survival, providing mechanistic evidence that disruption of CBX2-chromatin interactions compromises DNA damage tolerance and mitotic fidelity, potentially through suppression of FOXM1-driven transcriptional programmes. Moreover, this study demonstrates that measurable target gene silencing can be achieved within *ex vivo-*maintained GBM tissue; establishing a novel experimental framework for functional interrogation of gene targets within an intact tumour microenvironment.

Targeting CBX2 induced cell death in patient-derived GBM cell models, with similar trends observed in *ex vivo*-maintained GBM tissue. This finding is consistent with prior observations in glioma^14,15^, with concordant effects observed following both genetic perturbation and, for the first time in a GBM context, pharmacological inhibition of CBX2^13,16^. The convergence of these orthogonal approaches across model systems strengthens the evidence of CBX2 as a regulator of GBM cell survival and strengthens its relevance as a therapeutic target. The concordance between pharmacological inhibition and siRNA-mediated depletion, together with the consistency of the resulting phenotypic and transcriptional changes with those reported in other malignancies, including G_2_/M checkpoint dysregulation and mitotic stress^8,13,36,38^, supports the conclusion that the observed phenotypes are CBX2-dependent. Analysis of the effects of specific CBX2 inhibition via small molecule CBX2 inhibitors^39^ or CBX2-targeting peptides^40^ compared with pan-CBX inhibitors^41^ would further distinguish CBX2-specific effects from broader Chromobox family inhibition.

In other cancer contexts, CBX2 depletion has been shown to induce G_1_ or G_2_/M phase cell cycle arrest^8,13,36,42^. Contrary to these observations, CBX2 inhibition did not induce sustained cytostatic cell cycle arrest in the patient-derived GBM cells. However, it was demonstrated that targeting CBX2 in patient-derived GBM cells induced pronounced dysregulation of genes associated with G_2_/M checkpoint control, DNA damage repair and mitotic progression. Among the most significantly downregulated genes following CBX2 inhibition were the transcription factor *FOXM1* and its target gene *PLK1*. FOXM1 has emerged as a central mediator of therapeutic resistance in GBM through its regulation of DNA repair pathways and maintenance of proliferative capacity following genotoxic stress^43,44^. Direct pharmacological inhibition of FOXM1 has proven challenging due to its intrinsically disordered regions and conformational flexibility, which limit the availability of stable, well-defined binding pockets for small-molecule targeting^45^. Targeting upstream epigenetic regulators, like CBX2, that we show sustain FOXM1 mediated signalling may therefore represent a more viable therapeutic strategy.

The dysregulation of G_2_/M checkpoint regulatory genes in response to CBX2 inhibition in patient-derived GBM cells is consistent with previous studies in advanced prostate cancer whereby *CBX2* silencing resulted in downregulation of *FOXM1*, alongside downregulation of other mitotic regulators, including centrosomal protein 55 (CEP55)^8^. FOXM1, PLK1, and CEP55 form a functional axis; FOXM1 directly drives transcription of PLK1, whilst PLK1-dependent phosphorylation events regulate CEP55 activity, ensuring orderly cytokinesis^46^. Studies have demonstrated that CBX2 physically interacts with CEP55 in oral squamous cell carcinoma, promoting metastasis, proliferation, and angiogenesis through a signalling axis involving nuclear Factor kappa-B (NF-κB), methyltransferase-like 3 (METTL3), and src homology 2 domain-containing tyrosine phosphatase 2 (SHP2)^38^. Collectively, these findings support a model in which CBX2-chromatin binding is required to maintain the transcriptional networks that govern G_2_/M checkpoint integrity and faithful mitotic progression in GBM. In support of this, correlative analyses revealed significant positive associations between CBX2 expression and expression of G_2_/M checkpoint and mitotic regulatory genes, including FOXM1 and PLK1, in GBM patient tissue.

Consistent with suppression of the FOXM1-PLK1 regulatory axis, increased DNA damage was observed following CBX2 inhibition in patient-derived GBM cells, with similar trends observed following both CBX2 inhibition and siRNA-mediated CBX2 depletion in GBM tissue. At present, it remains unclear whether targeting CBX2 directly induces DNA damage, or whether CBX2-chromatin interaction may be required for DNA damage repair processes. Studies have demonstrated that CBX2 can undergo liquid-liquid phase separation to form condensates that cluster on DNA and nucleosomes, a property unique to CBX2 that is exerted independently of canonical PRC1^47^. This intrinsic chromatin affinity raises the possibility that CBX2 possesses non-canonical functions beyond transcriptional repression, perhaps contributing to the sensing of DNA damage or the spatial organisation/recruitment of DNA repair machinery to maintain genome integrity. Supporting this notion, studies have demonstrated that CBX2 is recruited to and immobilised at mitotic chromosomes, where it acts as an anchor to retain other PcG proteins, preserving epigenetic memory across cell division^48^. Furthermore, loss of CBX2 has been shown to induce severe centromere and telomere defects, leading to chromosomal instability^49^; reinforcing a role for CBX2 in safeguarding chromosomal integrity during mitosis.

The DNA damage induction phenotype observed following CBX2 inhibition is also consistent with transcriptional dysregulation of FOXM1. Loss of FOXM1 has been shown to sensitise cancer cells to DNA damage and impair mitotic fidelity, resulting in cell death through mitotic catastrophe^50^. Crucially, we observed that GBM cells were able to enter mitosis whilst harbouring unrepaired DNA damage. Considered alongside the transcriptional dysregulation of G_2_/M associated genes, but absence of sustained cell cycle arrest or G_2_/M checkpoint activation, these data strongly indicate bypass of the G_2_/M checkpoint, a well-established trigger of mitotic catastrophe^32^. Future assessment of multinucleation, multipolar spindle formation, and polyploidy would provide additional resolution of the mitotic defects preceding apoptotic cell death and strengthen the mechanistic link between CBX2 inhibition and mitotic catastrophe.

Whilst consistent trends were observed following CBX2 perturbation in GBM tissue, there was heterogeneity in treatment response, which, coupled with modest cohort numbers limit statistical power and precludes stratification by molecular subtype. Nevertheless, samples with higher baseline CBX2 expression exhibited greater responses to both pharmacological inhibition and depletion of CBX2. The concordance of this association across two independent experimental approaches strengthens the evidence that the observed phenotypes are associated with disrupted CBX2 activity, and that elevated CBX2 expression may identify tumours with greater functional dependency on CBX2.

Collectively, these findings identify CBX2-chromatin interactions as a potential therapeutic vulnerability in GBM. Preventing CBX2-chromatin binding disrupted transcriptional programmes associated with DNA repair and mitotic progression, ultimately leading to cell death.

## Required Statements

### Ethics

This project received approval from the Yorkshire & The Humber South Yorkshire Research Ethics Committee and the NHS Health Research Authority (REC reference: 23/YH/0260, IRAS ID: 332923). Tissue samples were obtained from patients undergoing debulking surgery at Hull Royal Infirmary (HRI; Hull University Teaching Hospitals NHS Trust) between 2024 and 2026. Informed, written consent was obtained from patient donors by the neuro-oncology team at HRI.

## Funding

Brain Research UK PhD Studentship Award to D.M (PHD -100050).

## Conflict of Interest

The authors declare no conflict of interest.

## Authorship

Project conceptualisation: M.A.W. PhD studentship supervision: M.A.W and J.G. Experimental design: M.A.W, J.G, and D.M. Data analysis, interpretation and visualisation: M.A.W, J.G and D.M. Experimental work: D.M and G.L. Patient donor identification, consenting and clinical data acquisition: M.A and S.S. Surgery and supplying tissue samples: S.A, C.R and A.R. Histopathology guidance: I.S.S. Original manuscript draft: D.M. Reviewing and editing manuscript: M.A.W, J.G and D.M. All authors have read and agreed to the manuscript.

## Data Availability

The RNA sequencing data discussed in this article are available in the NCBI’s Gene Expression Omnibus (GEO) repository; accession number (GSE345625). All other data presented in this study are available in the article and supplementary information.

## Acknowledgements

The authors would like to thank Emily Dykhuizen (Purdue University) for providing the SW2_152F (CBX2 inhibitor) and Lucy Stead (University of Leeds) for providing the patient-derived GBM cells (GBM63 and GBM58).

## Notes

### Competing Interest Statement

The authors have declared no competing interest.

