## Supplementary Table 1 for "Targeting CBX2 induces DNA damage, mitotic stress and cell death in glioblastoma"

### Supplementary Information

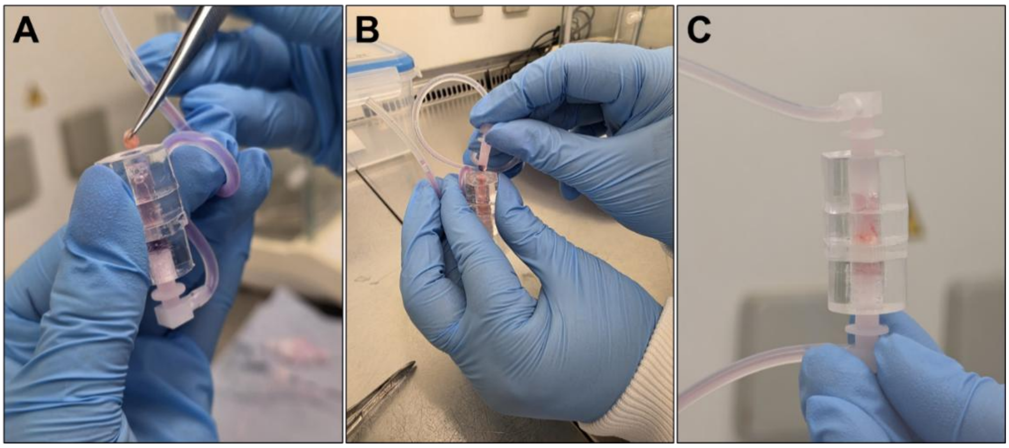


***Supplementary Figure 1. Microfluidic perfusion device set-up. A:*** *The output tubing is elevated above the input so that media is retained in a closed system to allow tissue samples to be transferred into the tissue chamber.* ***B:*** *Menisci at the tip of the input Luer and the inlet component are joined to avoid air bubble introduction.* ***C:*** *Input tubing is firmly pressed into the device to complete the chip set-up.*

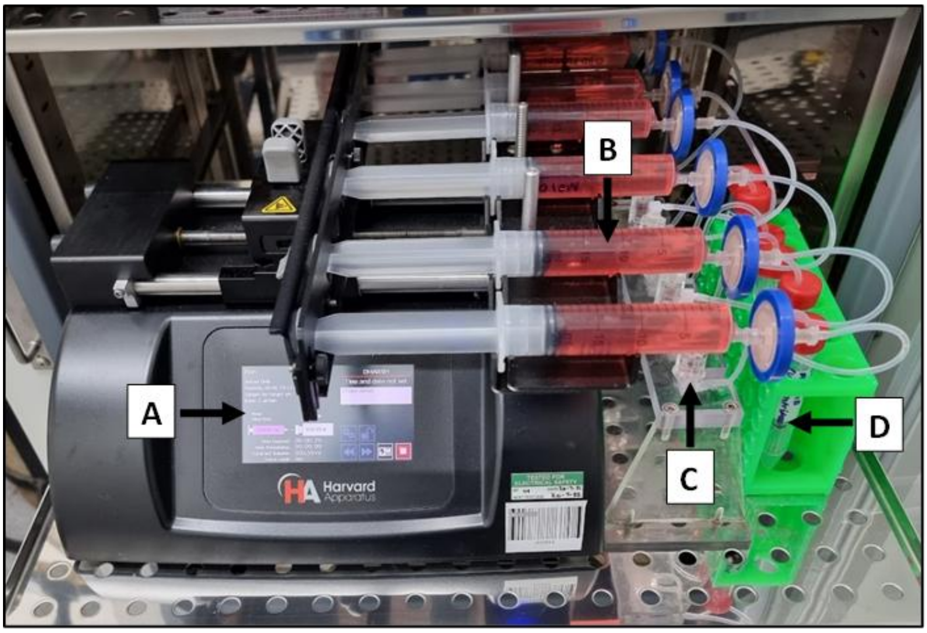


***Supplementary Figure 2. Microfluidic device set-up inside of a 37°C incubator. A:*** *Harvard Apparatus PHD 2000 Infusion pump, infusion is set at 2 μL/min**.*** ***B:*** *Syringe containing treatment medium attached to a 0.2 μm filter.* ***C:*** *Assembled PMMA chips containing tissue specimens.* ***D:*** *Labelled tubes into which microfluidic effluent is collected.*

***Supplementary Table 1. Sequences of Accell™ siRNA used for transfections.***

| siRNA | Target Gene | Sequence (5′ – 3′) or Catalogue ID (Accell™) | Manufacturer |
| --- | --- | --- | --- |
| siSCR | N/A | UGGUUUACAUGUCGACUAA | Horizon Discovery Ltd |
| siCBX2 | CBX2 | GCAAGGGCAAGCUGGAGUA | Horizon Discovery Ltd |

*Lyophilised Accell™ siRNA were resuspended in molecular grade water to yield 100 µM stock solutions, concentration was verified by UV spectrophotometry at 260 nm using a NanoDrop™ 2000 spectrophotometer; 1 µM = 13.3 ng/µL.*

***Supplementary Table 2. Antibodies used for western blot analysis.***

| Antibody | Type | Source/ Isotype | Clonality | Dilution | Supplier | Catalogue No. |
| --- | --- | --- | --- | --- | --- | --- |
| **Anti-CBX2** | $1^o$ | Rabbit IgG | Polyclonal | 1:1000 | Abcam | ab80044 |
| **Anti-CBX2** | $1^o$ | Rabbit IgG | Polyclonal | 1:1000 | Proteintech | 15579-1-AP |
| **Anti-α-tubulin** | $1^o$ | Mouse IgG2b | Monoclonal | 1:10000 | Proteintech | 66031-I-Ig |
| **Anti-CDK1** | $1^o$ | Mouse IgG2a | Monoclonal | 1:1000 | CST | #9116 |
| **Anti-phospho-CDK1 (Tyr15)** | $1^o$ | Rabbit | Polyclonal | 1:1000 | CST | #9111 |
| **Anti-FOXM1** | $1^o$ | Rabbit IgG | Monoclonal | 1:1000 | CST | #20459 |
| **Anti-PLK1** | $1^o$ | Rabbit IgG | Monoclonal | 1:1000 | CST | #4513 |
| **Anti-Mouse HRP** | $2^o$ | Rabbit | Polyclonal | 1:2500 | Agilent Dako | P0260 |
| **Anti-Rabbit HRP** | $2^o$ | Goat | Polyclonal | 1:2500 | Agilent Dako | P04481-2 |
| **Anti-mouse IRDye® 800CW** | $2^o$ | Goat | Polyclonal | 1:10000 | LI-COR | 926-32210 |
| **Anti-rabbit IRDye® 680RD** | $2^o$ | Goat | Polyclonal | 1:10000 | LI-COR | 926-68071 |

*HRP; horseradish peroxidase, 1o; primary antibody, 2o; secondary antibody, CST; Cell signalling technology.*

***Supplementary Table 3. Gene expression profiling primers.***

| Target Gene | Strand | Sequence (5’ – 3’) | Gene Accession Number | Manufacturer |
| --- | --- | --- | --- | --- |
| **CBX2** | F | GCTCCAAAGCCAGACTAACA | NM_032647 | IDT |
| | R | CAGGGACAGACATCCTCATTTC | | |
| **RPL13A** | F | CCTGGAGGAGAAGAGGAAAGAGA | NM_012423 | Merck |
| | R | TTGAGGACCTCTGTGTATTTGTCAA | | |
| **FOXM1** | F | GCAAGGTCTCCTTCTGGACC | NM_021953 | IDT |
| | R | CGGTCGTTTCTGCTGTGATTC | | |
| **CDK1** | F | CCCTTTAGCGCGGATCTACC | NM_001786 | IDT |
| | R | CATGGCTACCACTTGACCTGT | | |
| **CCNB1** | F | GCACTTCCTTCGGAGAGCAT | NM_031966 | IDT |
| | R | ACTTGTTCTTGACAGTCCATTCAC | | |
| **WEE1** | F | GTACTGCGCAGATGACCACT | NM_003390 | IDT |
| | R | CGAGCTTTGGAGAGCAAACTTTTA | | |
| **CDC25C** | F | TCAAGTCTTCGCCTGTGTCC | NM_001790 | IDT |
| | R | CAGGAGAAAAACAAAACCTAGCTCA | | |
| **AURKB** | F | TCACCCCATCTGCACTTGTC | NM_004217 | IDT |
| | R | TGTGAAGTGCCGCGTTAAGA | | |
| **AURKA** | F | CCTACAAAAGAATATCACGGG | NM_003600 | IDT |
| | R | CAAGTACTTCTCTGAGCATTG | | |
| **PLK1** | F | GACAAGTACGGCCTTGGGTA | NM_005030 | IDT |
| | R | TGCAGGCTGTCACCATCATT | | |

*CBX2; Chromobox 2, IDT; Integrated DNA Technologies, RPL13A Ribosomal protein L13A, FOXM1; Forkhead box protein M1, CDK1; Cyclin-dependent kinase 1, CCNB1; Cyclin B1, WEE1; WEE1 G2 checkpoint kinase, CDC25C; Cell division cycle 25C, AURKB; Aurora kinase B, AURKA; Aurora kinase A, PLK1; Polo-like kinase 1. Primers purchased from IDT were designed using NCBI Primer-BLAST and, where possible, targeted exon-exon junctions to minimise amplification of genomic DNA.*

***Supplementary Table 4.  Antibodies used for immunofluorescent analyses.***

| Antibody | Source/ Isotype | Clonality | Dilution | Supplier | Catalogue No. |
| --- | --- | --- | --- | --- | --- |
| **Purified anti-H2A.X Phospho (Ser139)** | Mouse IgG1, κ | Monoclonal | 1:100 | BioLegend | 613402 |
| **Phospho-Histone H3 (Ser10)** | Rabbit IgG | Polyclonal | 1:100 | CST | #9701 |
| **Rabbit (DA1E) mAb IgG XP® Isotype Control** | Rabbit IgG | Monoclonal | 1:100 | CST | #3900 |
| **Mouse (G3A1) mAb IgG1 Isotype Control** | Mouse IgG1, κ | Monoclonal | 1:100 | CST | #5415 |
| **Anti-rabbit IgG (H+L), F(ab')2 Fragment (Alexa Fluor® 594 Conjugate)** | Goat | n/a | 1:250 | CST | #8889 |
| **Anti-mouse IgG (H+L), F(ab')2 Fragment (Alexa Fluor® 488 Conjugate)** | Goat | n/a | 1:500 | CST | #4408 |

*IgG1; immunoglobulin G1.  CST; Cell Signalling Technology.*

***Supplementary Table 5.  Antibodies used for immunohistochemical analyses.***

| Antibody | Source/ Isotype | Clonality | Dilution | Supplier | Catalogue No. |
| --- | --- | --- | --- | --- | --- |
| **Cleaved PARP (Asp214) (D64E10) XP®** | Rabbit IgG | Monoclonal | 1:50 | CST | #5625 |
| **Cyclin A2 (E6D1J) XP®** | Rabbit IgG | Monoclonal | 1:300 | CST | #67955 |
| **FoxM1 (D3F2B)** | Rabbit IgG | Monoclonal | 1:100 | CST | #20459 |
| **Phospho-Histone H2A.X (Ser139) (20E3)** | Rabbit IgG | Monoclonal | 1:200 | CST | #9718 |
| **CBX2** | Rabbit IgG | Polyclonal | 1:100 | Proteintech | 15579-1-AP |
| **Rabbit (DA1E) mAb IgG XP® Isotype Control** | Rabbit IgG | Monoclonal | * | CST | #3900 |

**Dilution experiment dependent; antibody used at same concentration as test antibody.*

***Supplementary Table 6. Overview of samples and CBX2 perturbations with number of IHC images analysed for each molecular marker.***

| Sample ID | CBX2 Perturbation | | Molecular Marker / No. Images Analysed | | | | | | | | |
|---|---|---|---|---|---|---|---|---|---|---|---|
| | **Inhibitor** | **K/D (+/-)** | **CBX2** | **Cleaved-PARP** | | **Cyclin A2** | | **γH2AX** | | **FOXM1** | |
| | | | | **Inhibitor** | **K/D** | **Inhibitor** | **K/D** | **Inhibitor** | **K/D** | **Inhibitor** | **K/D** |
| **S01** | ✓ | ✓ (+) | 20 | 15 | 15 | 15 | 15 | 15 | 10 | | 15 |
| **S02** | ✓ | | 30 | 30 | | | | 30 | | | |
| **S03** | ✓ | | 20 | 30 | | 30 | | 30 | | 30 | |
| **S04** | ✓ | ✓ (+) | 30 | 30 | 30 | 30 | 30 | 30 | | 30 | |
| **S05** | | ✓ (+) | 30 | | 30 | | 30 | | | | |
| **S06** | ✓ | ✓ (-) | 40 | 40 | 40 | 40 | 40 | 40 | | 40 | |
| **S07** | ✓ | ✓ (+) | 30 | 30 | 30 | 30 | 30 | 30 | 30 | 30 | 30 |
| **S08** | ✓ | ✓ (-) | 30 | 30 | 30 | 30 | 30 | 30 | 30 | 30 | 30 |
| **S09** | ✓ | ✓ (+) | 30 | 30 | 30 | 30 | 30 | 30 | 15 | 30 | 30 |
| **S10** | ✓ | ✓ (-) | 15 | 15 | | 15 | | 15 | | | |
| **S11** | ✓ | ✓ (-) | 15 | 15 | | 15 | 15 | 15 | 15 | 15 | 15 |

*K/D; CBX2 knockdown, (+) indicates successful CBX2 knockdown, (-) indicates unsuccessful CBX2 knockdown. Blank space indicates no perturbation/ analysis of molecular marker was not performed. For each molecular marker, no. images analysed represents the number of images acquired and analysed per slide and is representative of **three individual tissue sections per slide**.*

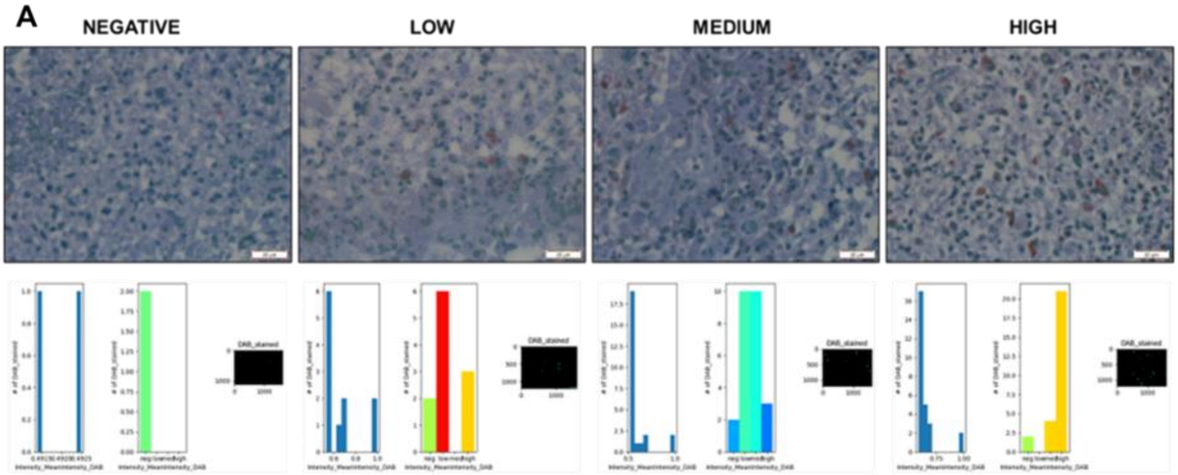


**B**

| | A | B | C | D | E | F | G |
| --- | --- | --- | --- | --- | --- | --- | --- |
| 1 | **File Name** | **No. "Low" Cells** | **No. "Medium" Cells** | **No. "High" Cells** | **No. Unstained Cells** | **No. DAB+ Cells** | **Total Cells** |
| 2 | CBX2_LOW | 54 | 4 | 0 | 280 | 58 | 338 |
| 3 | CBX2_MEDIUM | 2 | 84 | 20 | 242 | 106 | 348 |
| 4 | CBX2_HIGH | 0 | 34 | 84 | 244 | 118 | 362 |

**C**

| F | G | H |
| --- | --- | --- |
| **No. DAB+ Cells** | **Total Cells** | **% Positivity** |
| 58 | 338 | =(F2/G2)*100 |
| 106 | 348 | 30.45977011 |
| 118 | 362 | 32.59668508 |

**D**

| B | C | D | G | I | J | K |
| --- | --- | --- | --- | --- | --- | --- |
| **No. "Low" Cells** | **No. "Medium" Cells** | **No. "High" Cells** | **Total Cells** | **% Low** | **% Medium** | **% High** |
| 54 | 4 | 0 | 338 | =(B2/G2)*100 | [illegible] | 0 |
| 2 | 84 | 20 | 348 | 0.5747126 | 24.13793103 | 5.74712644 |
| 0 | 34 | 84 | 362 | 0 | 9.392265193 | 23.2044199 |

**E**

| I | J | K | L |
| --- | --- | --- | --- |
| **% Low** | **% Medium** | **% High** | **H-Score** |
| 15.976331 | 1.183431953 | 0 | =((1*I2)+(2*J2)+(3*K2)) |
| 0.5747126 | 24.13793103 | 5.74712644 | 66.09195402 |
| 0 | 9.392265193 | 23.2044199 | 88.39779006 |

$$\text{H-Score} = \\ ((1 \text{ x } \% \text{ Low}) + (2 \text{ x } \% \text{ Medium}) + (3 \text{ x } \% \text{ High}))$$

***Supplementary Figure 3. Preparation of the CellProfiler® H-Score analysis pipeline. A:*** *CBX2 IHC images (40x magnification) were manually inspected, and representative images of low, medium, and high intensity staining were selected and imported into the CellProfiler® pipeline (scale bar = 50 µm). Images of isotype control samples were included to determine the threshold for “negative” staining. The software assigned each image an arbitrary “mean intensity” value, based on the strength of the positive staining ranging from 0.00-1.00. These values were used to define intensity thresholds, which were used to classify each individual DAB+ cell within an image into pre-defined staining intensity categories: “low”, “medium”, and “high”.* ***B:*** *The software automatically detected each individual unstained and DAB-stained cell within an image, and exported this data into Microsoft Excel, alongside the number of cells within each of the intensity categories. The total cell count for each image was calculated by adding the unstained and DAB+ cell counts.* ***C:*** *Percentage CBX2 positivity was calculated by dividing the number of DAB+ cells by the total cell count.* ***D:*** *The percentage of cells in each category was determined by dividing the number of cells within each category by the total cell count.* ***E:*** *H-score, ranging from 0-300, was calculated using the equation shown. Once the CellProfiler® pipeline had been prepared, all analysis images were imported into the software, and the analysis ran. For each sample slide, ~30 images were obtained and analysed. The average percentage positivity and H-Score were then calculated for each sample.*

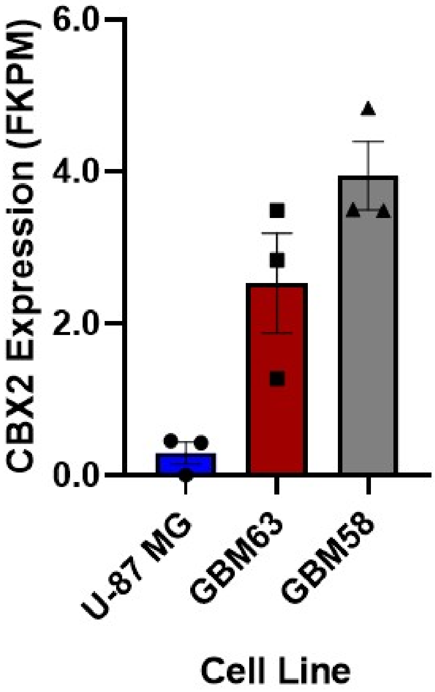


***Supplementary Figure 4. CBX2 expression in established and patient-derived GBM cell models.*** *CBX2 mRNA expression, expressed as fragments per kilobase of transcript per million mapped reads (FPKM). Data are presented as mean ± SEM, n=3.*

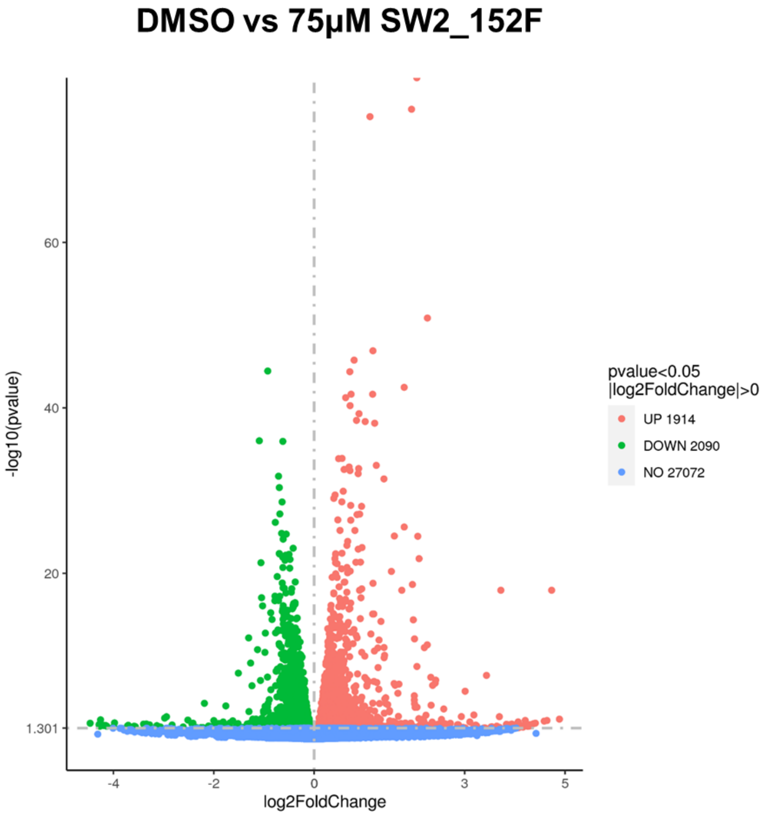


***Supplementary Figure 5. Volcano plot showing differential gene expression in GBM63 cells following treatment with 75 µM SW2_152F for 72 hours.*** *Red; upregulated genes (1,914), green; downregulated genes (2,090), blue; genes not significantly altered (27,072).*

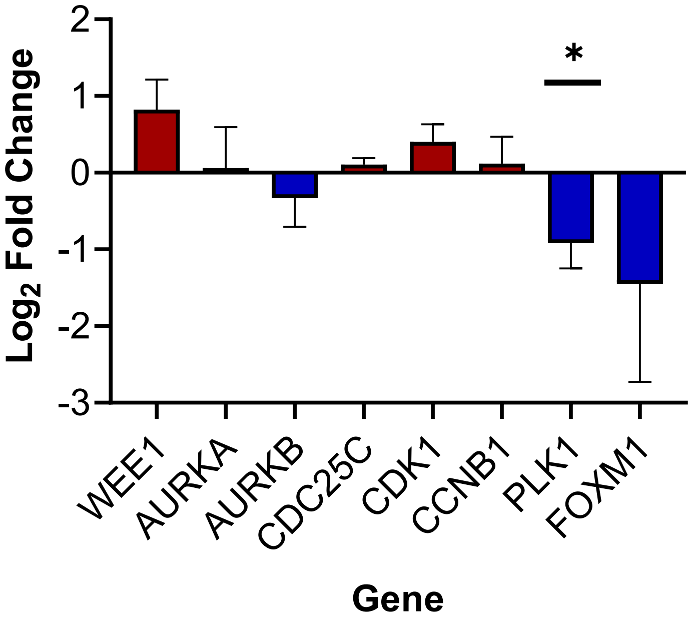


***Supplementary Figure 6. Analysis of G2/M associated genes in GBM58 cells following 75 µM SW2_152F treatment for 72 hours by RT-qPCR (comparative Ct method).*** *Expression of each of the G2/M associated genes was normalised to the expression of RPL13A; gene expression in the SW2_152F-treated cells was made relative to the respective control, then Log2 transformed. Data are presented as mean Log2 fold change ± SEM, n=3. Statistical significance was determined by one-sample t-test (hypothetical mean = 0.0), *$P<0.05$.*

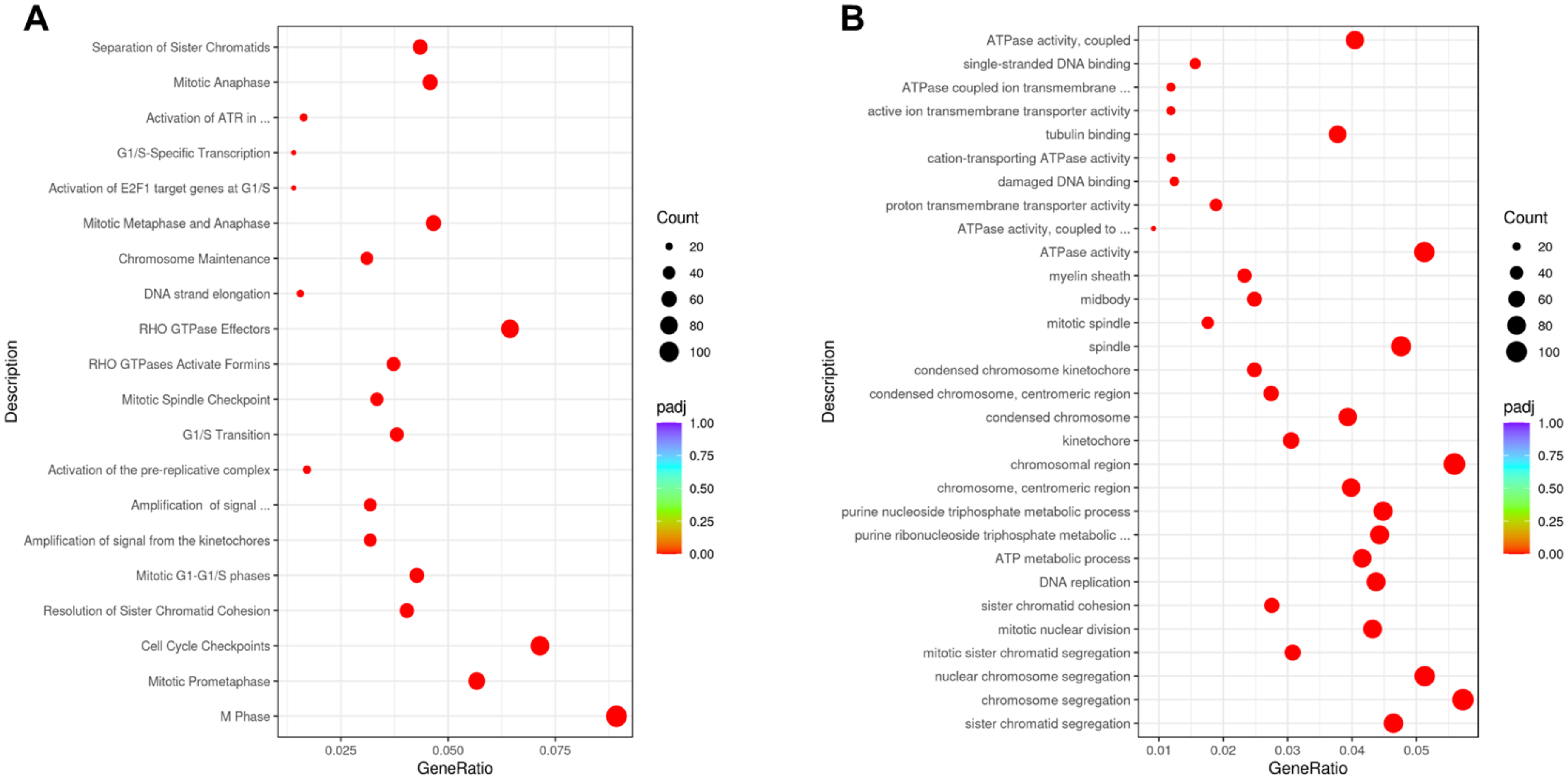



***Supplementary Figure 7. Enrichment analysis of significantly downregulated genes following CBX2 inhibition in GBM cells. Dot plots show the top significantly enriched Reactome (A) and Gene Ontology Biological Process (B) terms.*** *Circle size represents the number of downregulated genes contributing to each term, and colour indicates the adjusted p-value.*

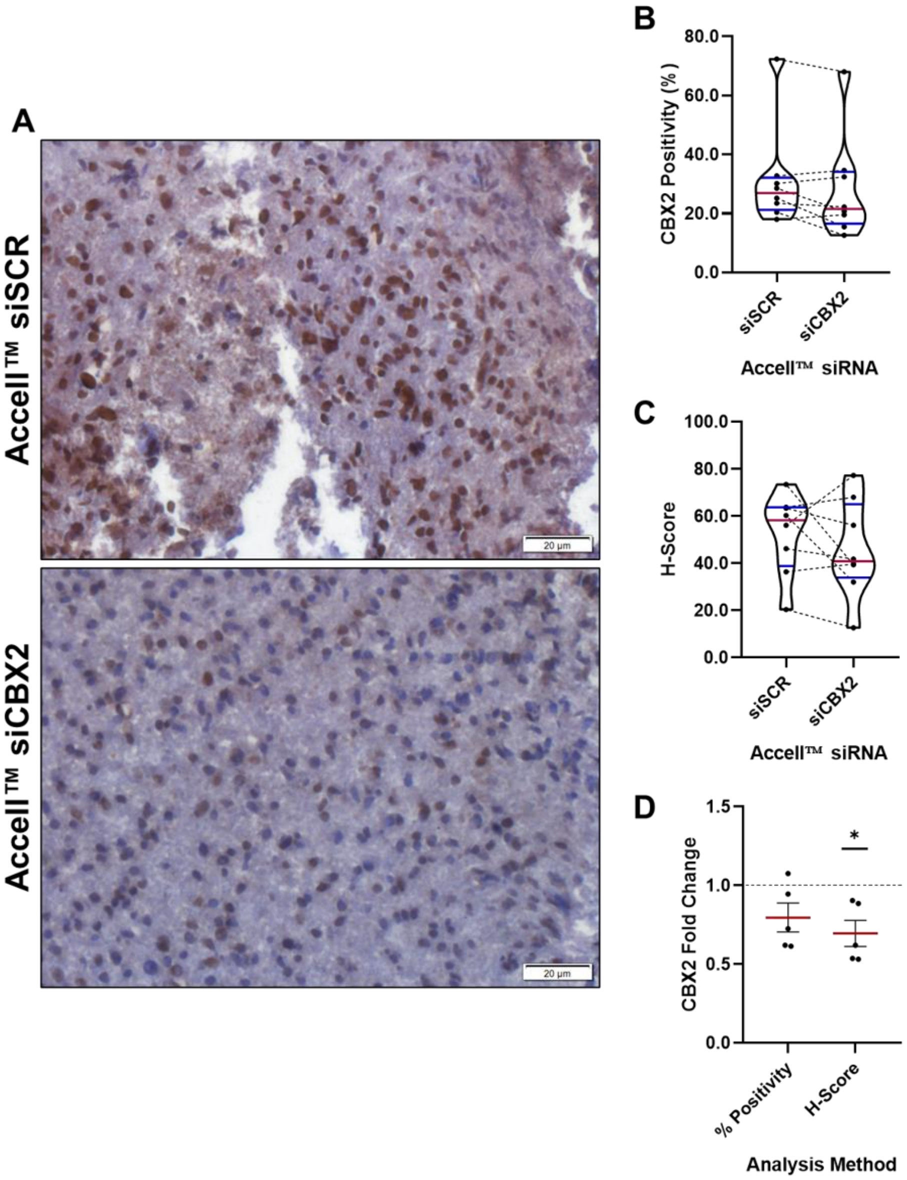


***Supplementary Figure 8. Immunohistochemical analysis of CBX2 expression in GBM tissue transfected with Accell™ siRNA**. Micro-dissected GBM tissue biopsies were maintained in microfluidic devices (at 37oC) with continuous perfusion (2 µL/minute) of medium containing 1 µM CBX2-targeting siRNA (siCBX2) or non-targeting control siRNA (siSCR). A: Representative IHC images (40x magnification). Scale bar = 20 µm. B: Overall percentage CBX2 positivity. For each patient sample, ~30 images were analysed using CellProfiler® software. The percentage (%) of CBX2 (DAB) positive cells was calculated for each image, and the average % positivity determined for each sample, $P=0.250$. C: CellProfiler® H-Score analysis, $P=0.328$. Dashed lines connect paired patient samples. Statistical significance was determined using the Wilcoxon signed-rank test. D: Fold change in CBX2 % positivity and H-Score (relative to the DMSO controls) in samples where knockdown was “successful”, defined by a reduction in H-Score following transfection with CBX2-targeting siRNA; data are presented as mean (red line) with SEM. Statistical significance was determined by one sample t-test (hypothetical mean = 1), *$P<0.05$.*

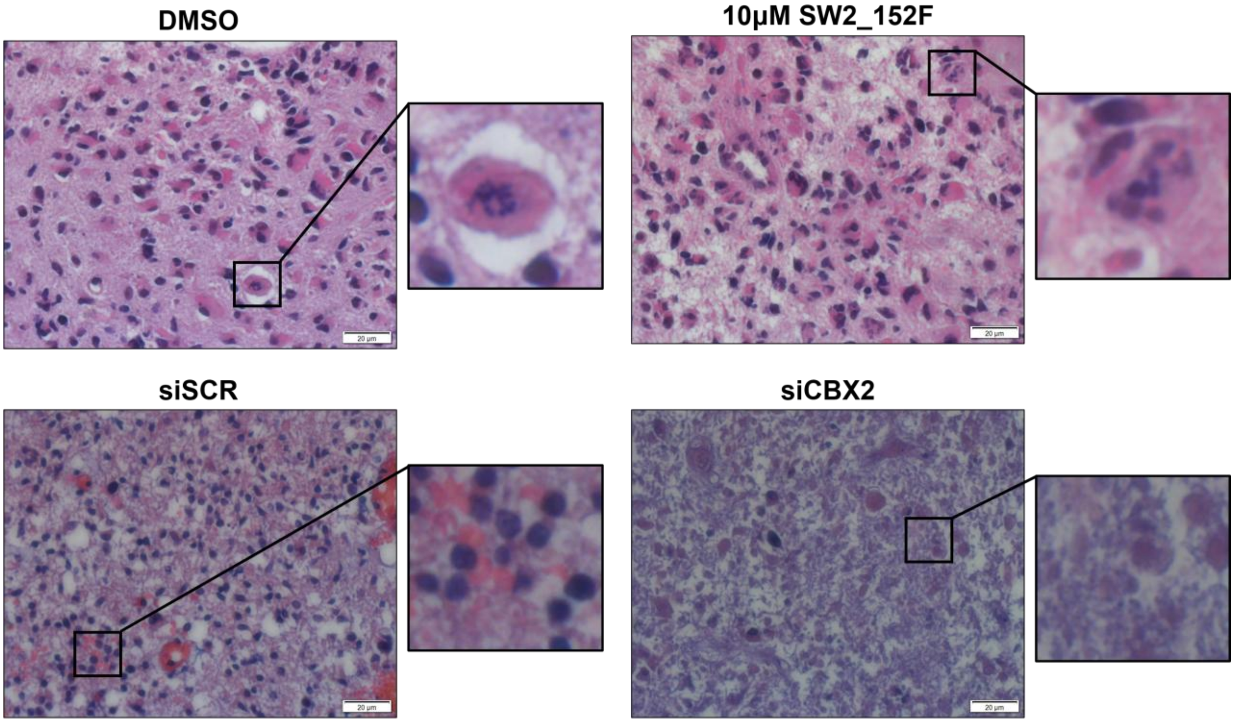


***Supplementary Figure 9. Representative images (40x magnification) of haematoxylin and eosin (H&E) stained GBM tissue following CBX2 inhibition and knockdown.*** *GBM tissue was treated with SW2_152F or 1 µM Accell™ siRNA for 72 hours. Insets show: (DMSO) mitotic figure indicating actively proliferating tumour, (SW2_152F) apoptotic figure, (siSCR) hyperchromatic nuclei indicative of viable tumour, and (siCBX2) highly eosinophilic bodies with no intact nuclear envelopes, indicative of cell death. Scale bars = 20 µm.*

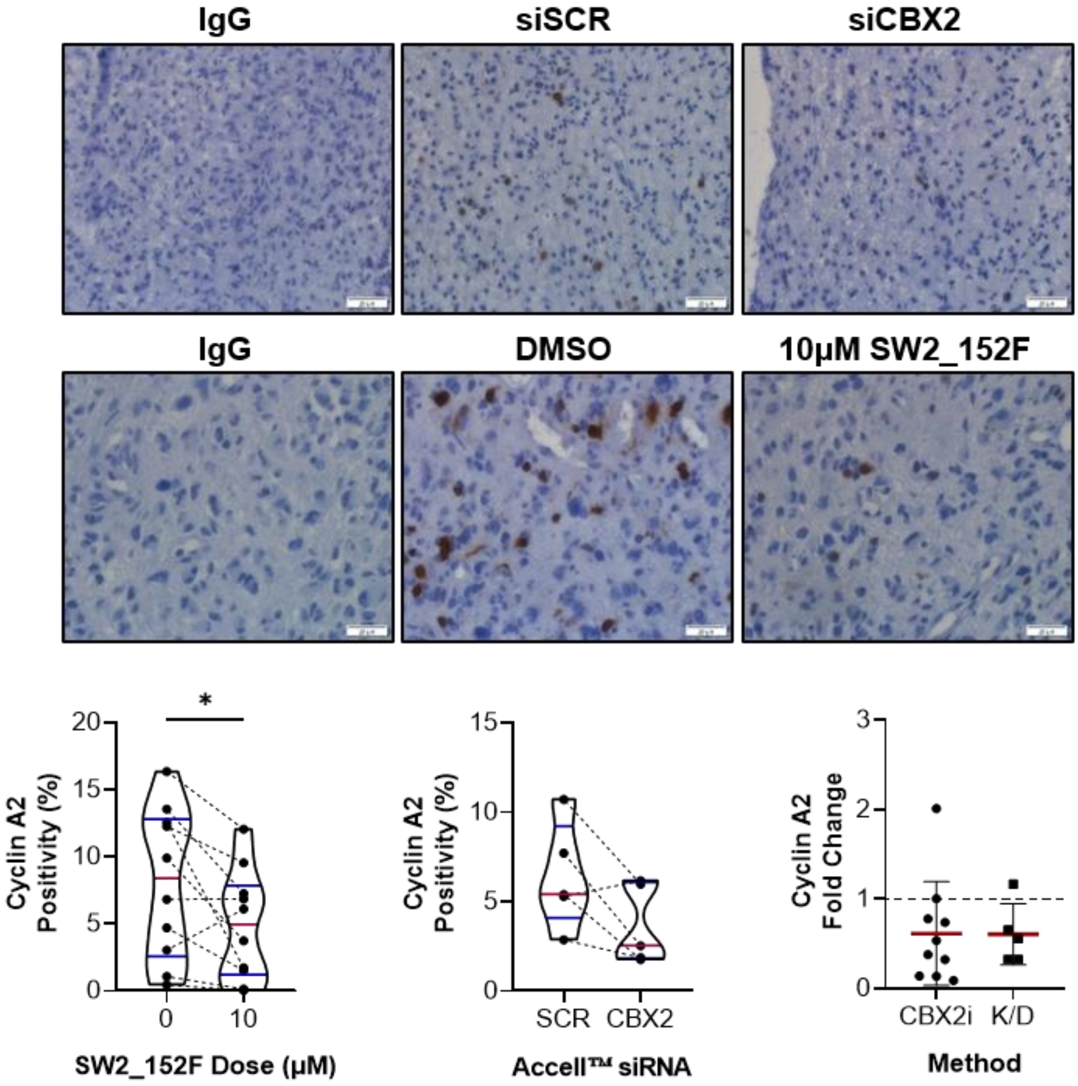


***Supplementary Figure 10. Immunohistochemical analysis of cyclin A2 to assess proliferation in GBM tissue following CBX2 inhibition (CBX2i, n=10) and knockdown (K/D, n=5).*** *Top panel shows representative images (40x magnification), scale bars = 20 µm. Cyclin A2 positivity (%); dashed lines indicate paired patient samples. Pink line; median, blue lines; upper and lower quartiles. Statistical significance was determined by paired t-test,* *$P<0.05$. *Cyclin A2 % positivity fold change (relative to the DMSO/siSCR controls); data are presented as mean (red line) with SEM. Statistical significance was determined by one sample t-test (hypothetical mean = 1.0).*

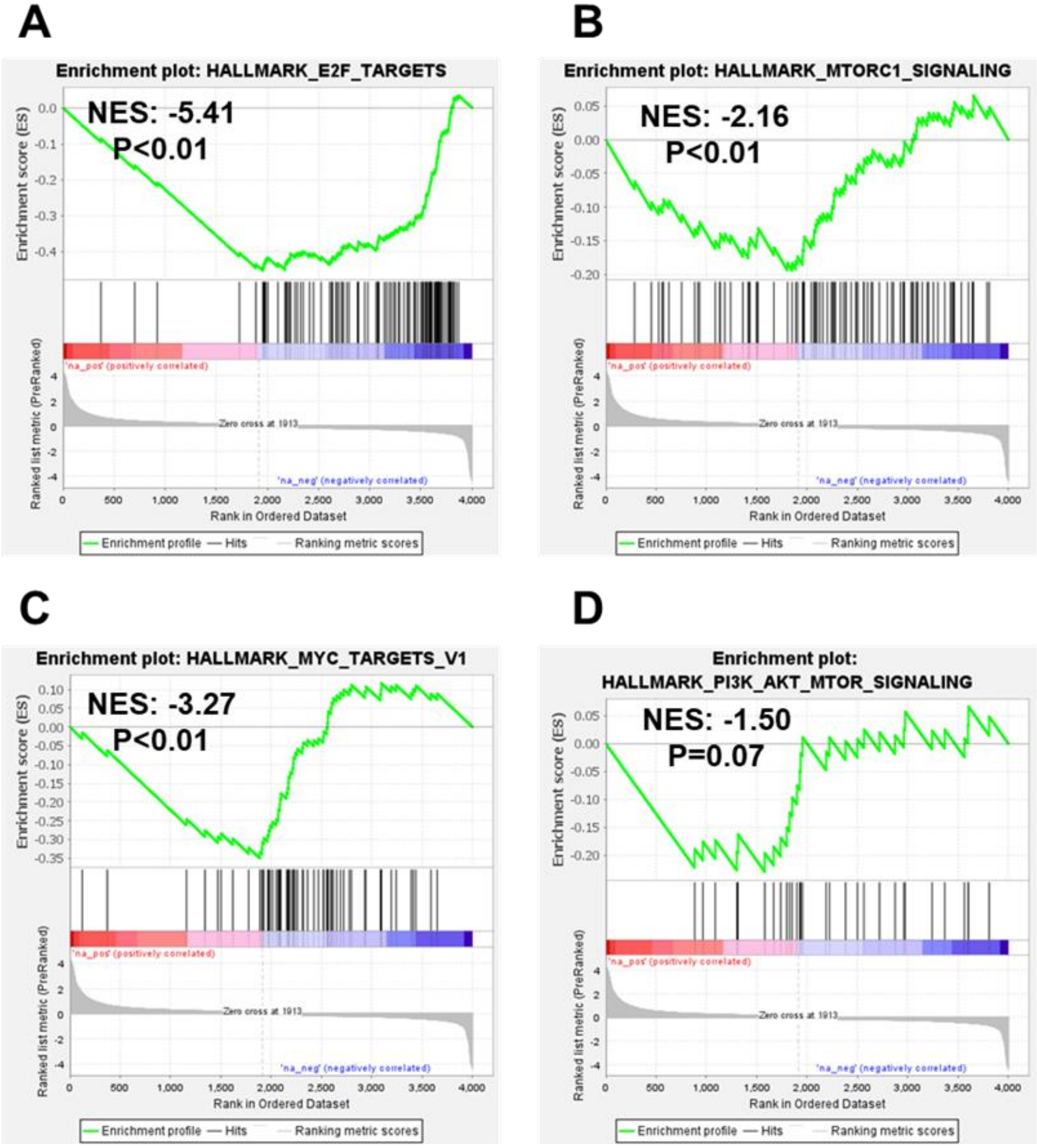


***Supplementary Figure 11. Gene signatures associated with pro-proliferative and oncogenic signalling pathways are downregulated in patient-derived GBM cells in response to CBX2 inhibition.*** *GBM63 cells were treated with 75 µM SW2_152F for 72 hours prior to RNA-sequencing analysis. Gene set enrichment analysis (GSEA) was performed on the CBX2-regulated transcriptome (defined as genes significantly (adjusted p-value < 0.05) up/down-regulated 1.5-fold following SW2_152F treatment, compared to the vehicle control), against the “Hallmark” curated dataset. GSEA revealed significant negative enrichment of genes associated with HALLMARK E2F TARGETS **(A)**, HALLMARK MTORC1 SIGNALING **(B)**, and HALLMARK MYC TARGETS V1 **(C)**. Negative enrichment of HALLMARK PI3K AKT MTOR SIGNALING **(D)** was also observed, though this was not significant (P=0.07). NES: Normalised enrichment score, P: nominal p-value.*

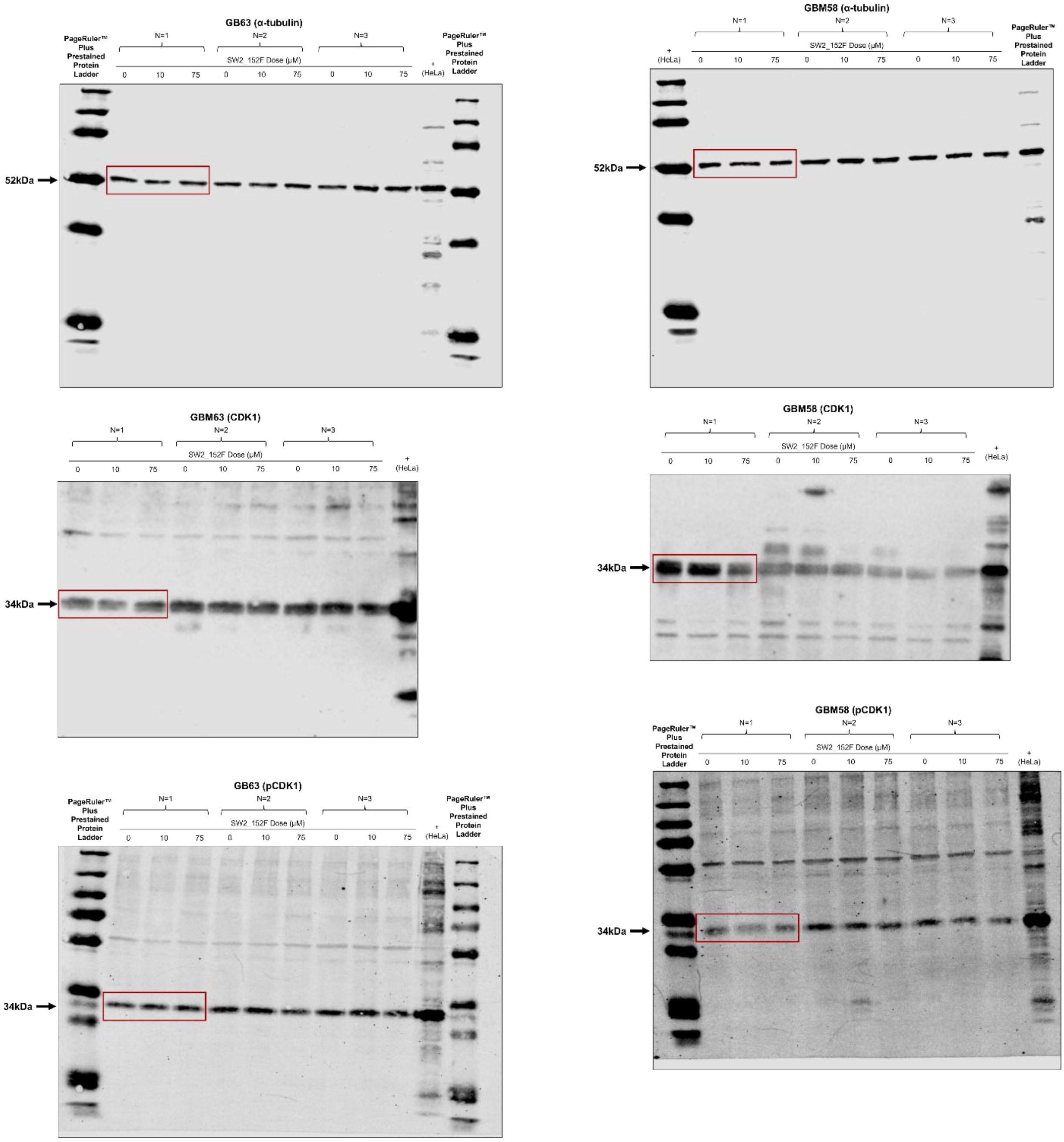



*Supplementary Figure 12. Uncropped CDK1/phospho-CDK1 (Try15) blots. Red box indicates area used in main text Figure 2.*

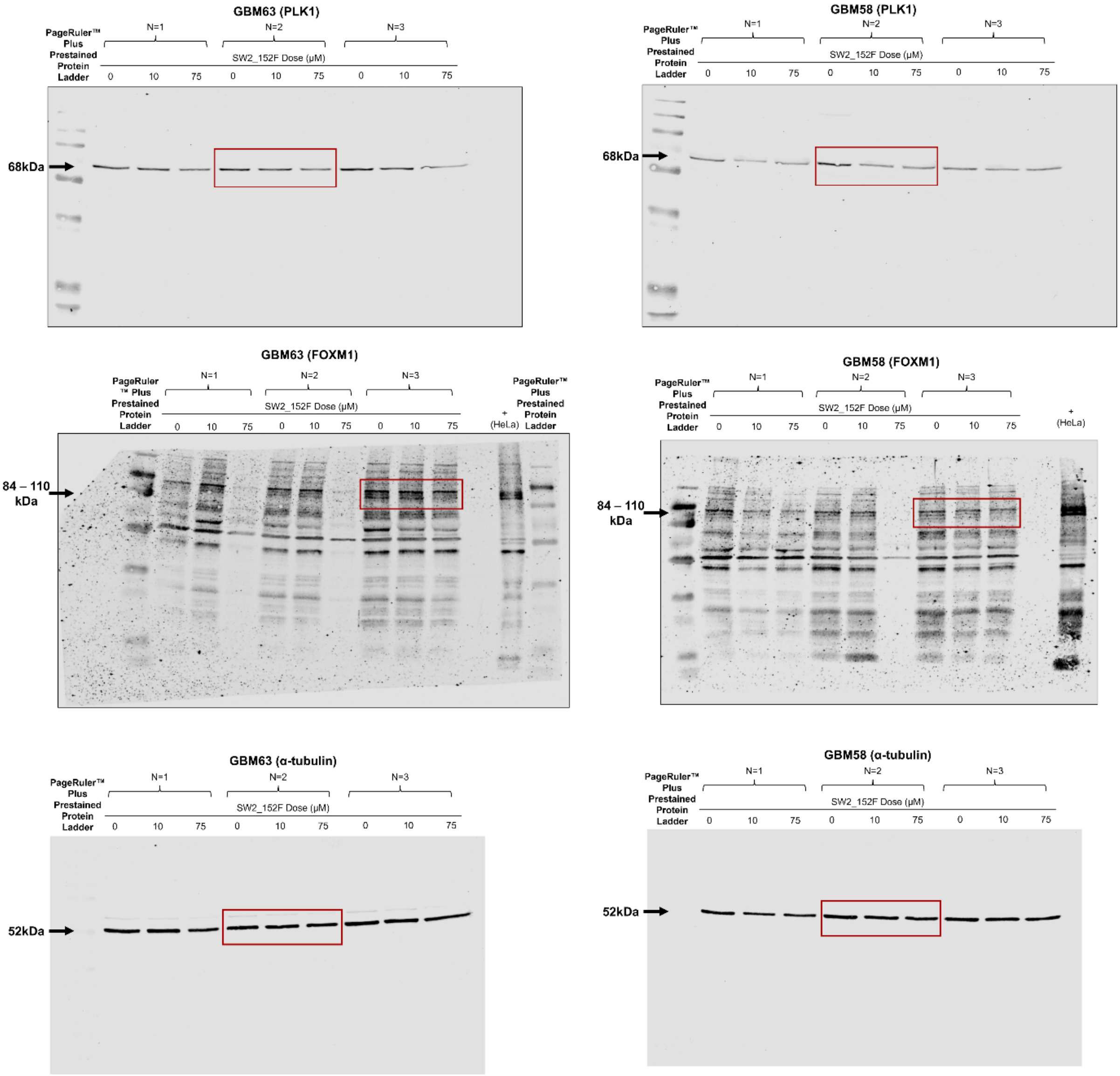



*Supplementary Figure 13. Uncropped FOXM1/PLK1 blots. Red box indicates areas used in main text Figure 2.*

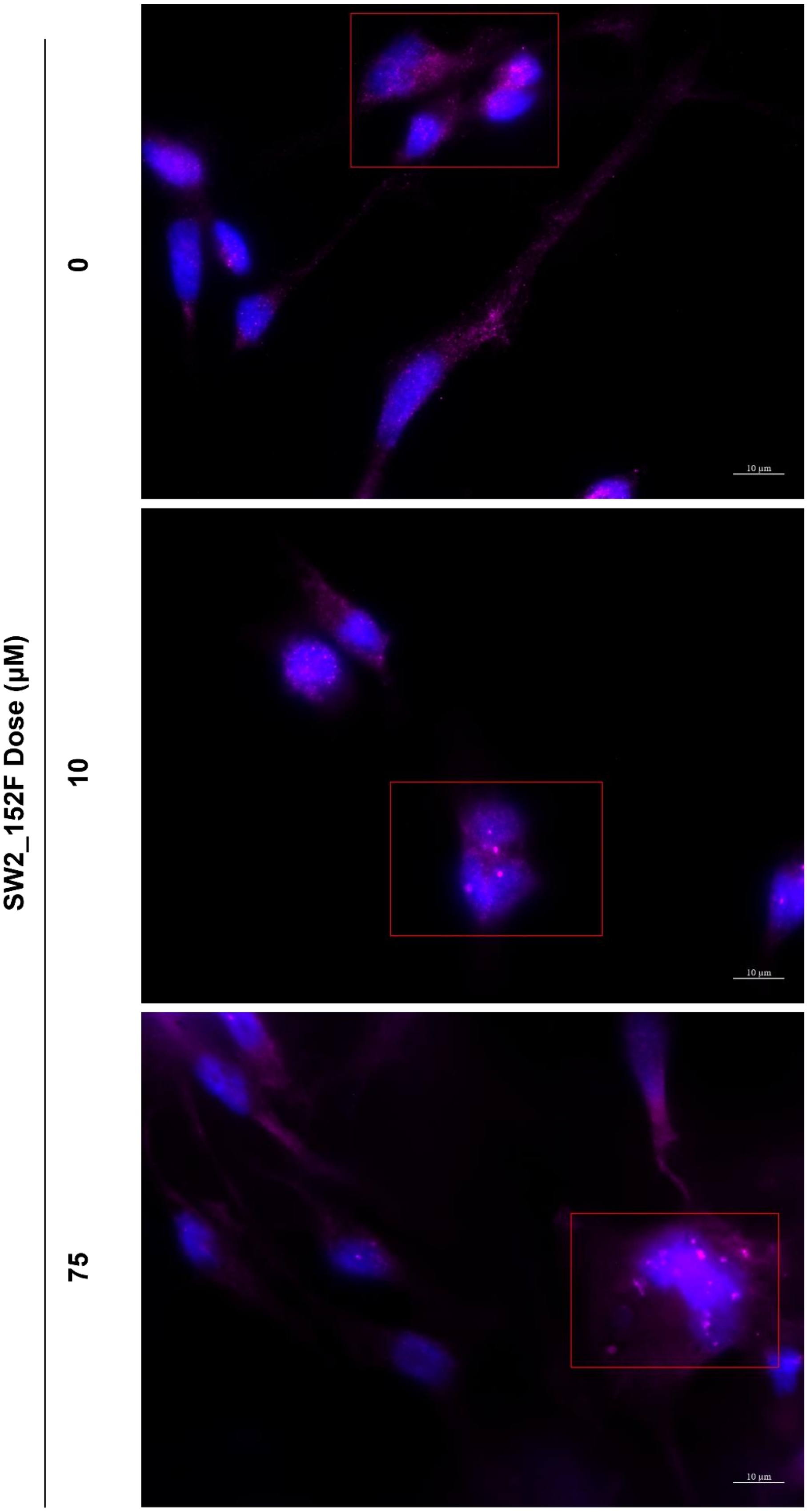


*Supplementary Figure 14. Uncropped γH2AX immunofluorescent images. Red boxes show expanded regions of interest shown in main text Figure 3.*

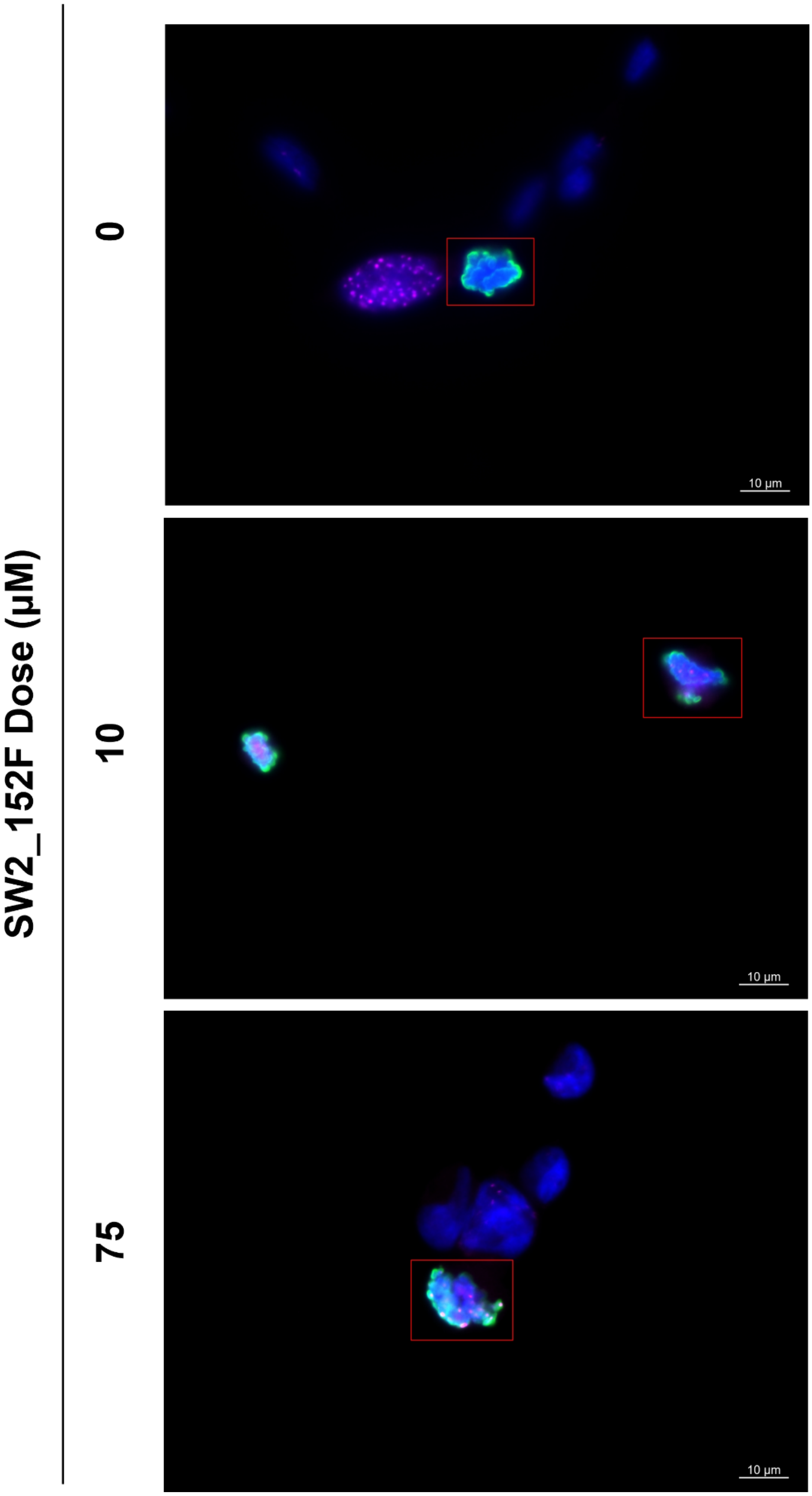


*Supplementary Figure 15. Uncropped γH2AX/pHH3 immunofluorescent images. Red boxes show expanded regions of interest shown in main text Figure 3.*
